# Silencing Chchd10 with antisense oligonucleotides ameliorates disease in a CHCHD10-S55L mouse model of mitochondrial cardiomyopathy

**DOI:** 10.64898/2026.11.30.770316

**Authors:** Kevin McAvoy, Nicole M. Sayles, Karen Ling, Onorina L. Manzo, Dazhi Zhao, Nneka Southwell, Inaya Laubach, Jalia Dash, David Eliezer, Annarita Di Lorenzo, Paymaan Jafar-Nejad, Giovanni Manfredi, Hibiki Kawamata

## Abstract

Mutations in the nuclear-encoded mitochondrial protein coiled-coil-helix-coiled-coil-helix domain containing 10 (CHCHD10) cause autosomal dominant disorders affecting the nervous system, heart, and skeletal muscle. CNS targeted gene silencing to mitigate gain-of-toxic-function of mutant *CHCHD10* is currently in clinical trials; however, this approach has not been tested for peripheral tissues. The CHCHD10-S55L knock-in mouse presents with progressive weight loss, myopathy, and early lethality associated with cardiac failure driven by proteinopathy and mitochondrial alterations. Here, we evaluated the therapeutic potential of systemically delivered antisense oligonucleotides (ASOs) targeting *Chchd10* in CHCHD10-S55L mice, beginning after disease onset. ASOs effectively silenced *Chchd10* mRNA in multiple peripheral tissues, including heart, liver, and skeletal muscle. We observed markedly decreased histological and molecular disease markers and mitochondrial dysfunction, improved heart function and body weight, and complete prevention of early lethality. Although detergent soluble CHCHD10 was diminished by ASOs, aggregated CHCHD10 remained in the heart. This suggests that labile proteoforms of mutant CHCHD10 are pathogenic and emphasizes the importance of preventing their production to achieve maximum therapeutic efficacy. Our results elucidate pathogenic mechanisms and identify *Chchd10* silencing as an effective therapeutic strategy for Chchd10-linked diseases and support the rationale for ongoing ASO clinical trials in *CHCHD10* amyotrophic lateral sclerosis.

## Introduction

Antisense oligonucleotides (ASOs) are an emerging therapeutic approach to treating genetic diseases. The mode of ASO delivery varies depending on the target. For example, systemic administration of ASO has gained approval for a variety of conditions, including some forms of muscle disease, notably Duchenne muscular dystrophy (1). On the other hand, for neurological disorders, such as familial amyotrophic lateral sclerosis (ALS) with superoxide dismutase 1 mutations (2) and spinal muscular atrophy (SMA) (3, 4), intrathecal administration of ASO is necessary. Moreover, depending on the disease mechanisms, different strategies (reactivation or suppression of gene expression) are employed (5). In the case of mutations with gain-of-function pathogenic mechanisms, which typically cause autosomal dominant diseases, silencing of gene expression by ASO targeting both mutant and wild type (WT) RNA offers the most direct approach, as long as decreasing the levels of the protein is safe.

Coiled-coil-helix-coiled-coil-helix domain containing 10 (CHCHD10, D10) mutations cause rare forms of autosomal dominant multisystem mitochondrial disorders, manifesting with neurological defects, myopathy, and cardiomyopathy (6, 7). The number of detailed clinical studies is still relatively small but reports of familial D10 mutations are increasing and genotype–phenotype associations are beginning to emerge. However, the molecular mechanisms that account for the distinct clinical manifestations remain to be elucidated. For example, p.G66V has been identified in individuals with Jokela-type late-onset SMA (8) and axonal Charcot–Marie–Tooth neuropathy (9), p.R15L is associated with ALS (10), the p.S59L variant has been linked to ALS, frontotemporal dementia (FTD), and myopathy (11), and the p.G58R mutation causes fatal myopathy and cardiomyopathy (12).

D10 is localized in the mitochondrial intermembrane space (IMS), where it associates with the inner membrane (IMM) (13). D10 interacts with its paralog CHCHD2 (D2), and is also thought to interact with other proteins, including P32 (13), MIC60 (14), and PHB (15). Although the precise biological functions of D10 and D2 are still unknown, genetic and experimental evidence suggests that disease causing variants confer gain-of-function or dominant-negative toxic properties (6, 7, 14, 16–19). In mice, constitutive knockout (KO) of D10 does not lead to shortened lifespan and does not recapitulate behavioral or molecular phenotypes observed in point mutants (7, 13, 20–22). Evidence suggests that D10 and its paralog D2 are functionally redundant to a degree, and simultaneous KO of both genes is required to cause mitochondrial abnormalities accompanied by mild phenotypic effects (23). Nevertheless, D10 is expressed in a variety of cell types throughout adulthood and constitutive loss of D10 in mammals impacts some aspects of neuromuscular junction integrity (21), adipose tissue function (24–26), and potentially other cell functions such as innate immune responses (27). None of these mild effects appears to be detrimental for the overall health of the animals, supporting the idea that D10-related diseases could be candidates for biallelic ASO therapy. Notably, an open label study of an intrathecally delivered biallelic ASO is underway in patients with ALS harboring the p.R15L D10 mutation (NCT07095686) and encouraging results have been reported in one treated individual (28). However, the safety and efficacy of ASO silencing of D10 in peripheral organs of adult animals affected with D10 mutations has not yet been investigated. This is clinically relevant because mutations in D10 cause severe myopathy and cardiomyopathy (12, 16).

In this study, we tested the therapeutic efficacy of systemic anti-D10 ASO administration *in vivo* in the p.S55L (p.S59L in humans) knock-in mouse (D10-S55L). D10-S55L mice suffer from myopathy and cardiomyopathy associated with mitochondrial integrated stress response (mtISR) and die of heart failure at approximately one year of age (17, 18, 23, 29–31). We show that weekly subcutaneous administration of D10 ASO effectively silences D10 expression in multiple tissues, rescues body weight loss, ameliorates heart pathology and function, alleviates mitochondrial stress, mtISR and mitochondrial dysfunction, and prevents early lethality in the D10-S55L mouse. These improvements were associated with a nearly complete elimination of NP-40 soluble D10, whereas large and harder to solubilize D10 aggregates were only modestly decreased. These findings suggest that the main pathogenic species of mutant D10 are oligo- or monomeric forms, rather than large aggregates. Importantly, our results support D10 ASO as a viable therapy for diseases associated with D10 mutations.

## Results

### In vivo validation and safety profile of systemically administered ASOs targeting D10

16 base (3-10-3) gapmer ASOs were designed against regions of *Chchd10* exon 5 (Fig. S1A). After selection of two candidates, we performed an initial pilot study in which 8 to 10-week-old WT C57BL6 mice received 50 mg/kg of ASO1 or ASO2 via weekly subcutaneous injections for 4 weeks. Both ASOs significantly reduced D10 mRNA in the heart and various skeletal muscles, including quadriceps, tibialis anterior, and diaphragm (Fig. 1A-D), demonstrating widespread delivery to multiple tissues that are relevant to muscular diseases.

**Figure. 1.**
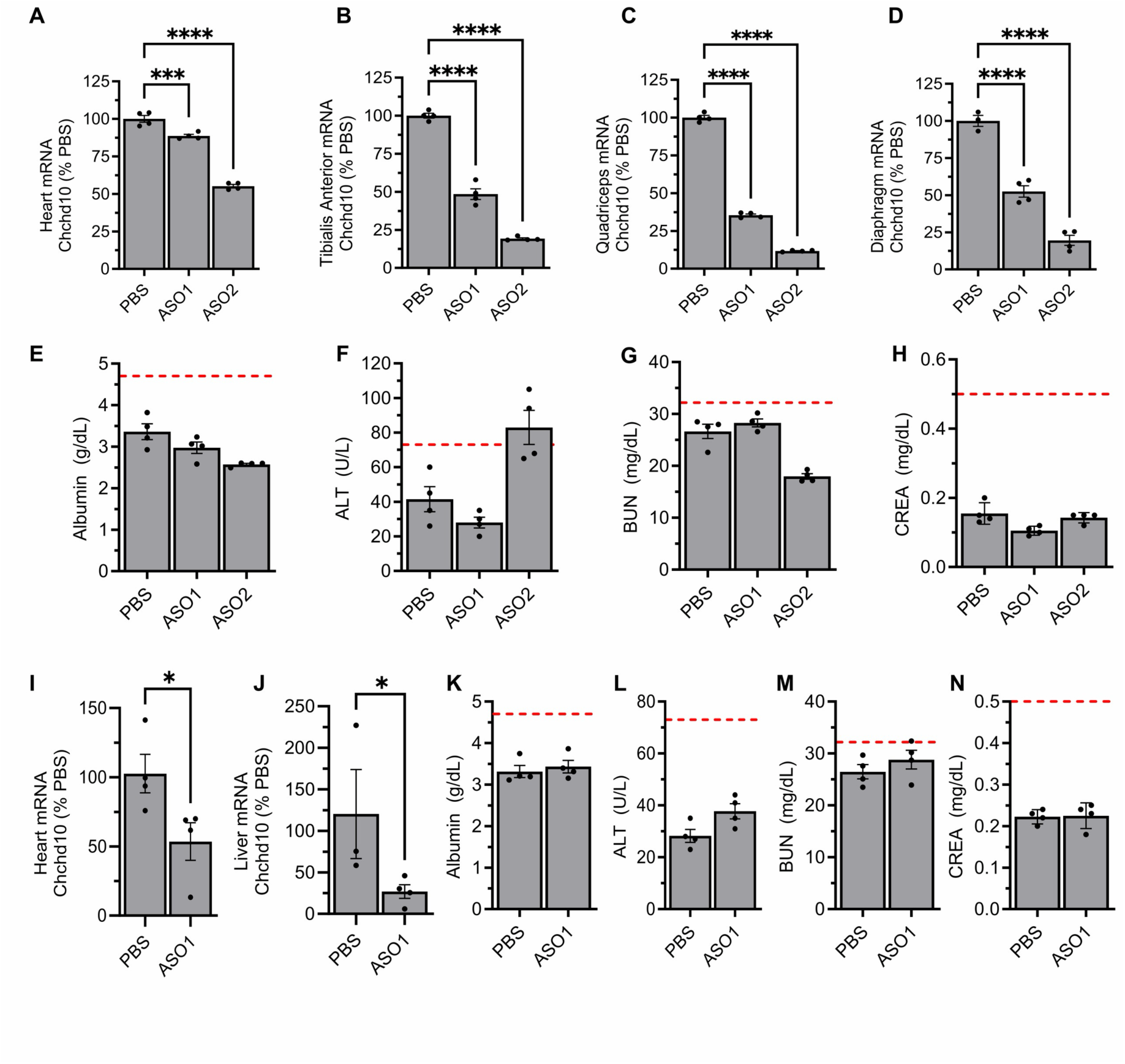
Validation and safety profile of systemically administered D10 ASOs **A-D)** qPCR results for *Chchd10* mRNA from striated muscle tissue after 4 weekly subcutaneous injections (50 mg/kg) of PBS, ASO1, or ASO2. **E-H)** Serum chemistry results after 4 weekly subcutaneous injections. Tests include albumin, alanine transaminase (ALT), urea nitrogen (BUN), and creatinine (CREA). The top of the reference ranges is indicated by red dashed lines. **I, J)** qPCR results for *Chchd10* mRNA from heart and liver after 12 weekly subcutaneous injections of ASO1 at 25 mg/kg. **K-N)** Serum chemistry results after 12 weekly subcutaneous injections of ASO1 at 25 mg/kg. For **A-N**, all data are presented as mean ± SEM. Dots represent individual animals, n = 3-4. For **A-D** and **I-J** data are presented relative to the mean of PBS-only controls. Groups were compared by one-way ANOVA. Multiple pairwise comparisons were corrected by Holm-Šídák test, otherwise Fisher’s test was used. *P<0.05, **P<0.01, ****P<0.001.

Given the propensity for ASO to concentrate in the liver and kidney (32), we performed routine blood chemistry tests for markers of liver and kidney function. Serum levels of albumin, alanine transaminase (ALT), urea nitrogen, and creatinine were found to be within normal reference range (33–35) for ASO1 (Fig. 1E-H), whereas ALT levels for ASO2 were modestly elevated (Fig. 1F). We proceeded with a second treatment paradigm to further test efficacy and toxicity, by delivering ASO1 over a longer duration (12 weeks) at the dose of 25 mg/kg. We observed a greater reduction of D10 mRNA in heart compared to 4 weeks treatment, and a strong reduction in liver (∼47% and ∼74%, respectively) (Fig. 1I, J), and blood chemistry tests showed no indications of liver or kidney toxicity (Fig. 1K-N). Taken together, these findings indicated that weekly subcutaneous injections of ASO1 at 25mg/kg is a safe and effective paradigm for long-term D10 silencing in mice.

### Systemic D10 ASO ameliorate disease symptoms and prevent lethality in D10-S55L mice

To assess whether systemic delivery of ASO against *Chchd10* can prevent disease progression in a mouse model of D10 myopathy and cardiomyopathy, we treated D10-S55L mice with 25 mg/kg D10 ASO via weekly subcutaneous injection, beginning at 150 days of age (Fig. S2A), corresponding to the early-symptomatic phase of disease (17, 18, 29). Although ASO for peripheral RNA targeting can also be administered intravenously, we chose subcutaneous administration because it is less invasive for repeated dosing over the long treatment period of this study. We compared lifespan, body weight, serum mitokines, and histology to vehicle-treated WT and D10-S55L littermates. Vehicle treated mutant mice (D10-S55L^PBS^) had a characteristic shortened lifespan, with a median of 385 days of age to reach the humane end point, and the entire D10-S55L^PBS^ cohort reached the humane end point by 414 days of age (Fig. 2A). Early lethality was completely prevented by treatment with ASO, as the entire D10-S55L^ASO^ cohort survived until 420 days of age, when mice were sacrificed for pathology and molecular studies. Body weight measurements of male and female mice were taken throughout the duration of the treatment. As expected, D10-S55L mice were smaller than WT at the start of the study and D10-S55L^PBS^ had severely reduced body weight gain from 150 days of age to end point (Fig. 2B, C). By 375 days of age, mean body weight of D10-S55L^PBS^ was 21.3 ± 0.6 g and 27.6 ± 1.6 g for females and males respectively, compared to 24.9 ± 2.0 g and 33.0 ± 1.5 g for WT. ASO treatment normalized weight gain over this period, with female and male D10-S55L^ASO^ mice reaching mean body weights at 375 days of 26.1 ± 2.6 g and 32.9 ± 3.5 g respectively. Notably, in both female and male D10-S55L^ASO^ mice, 8 weeks of ASO treatment were sufficient to recover normal weight. No differences in food consumption were observed between WT males and D10-S55L males treated with PBS or ASO (Fig. S2B), indicating that weight recovery was not due to increased food intake.

**Figure 2.**
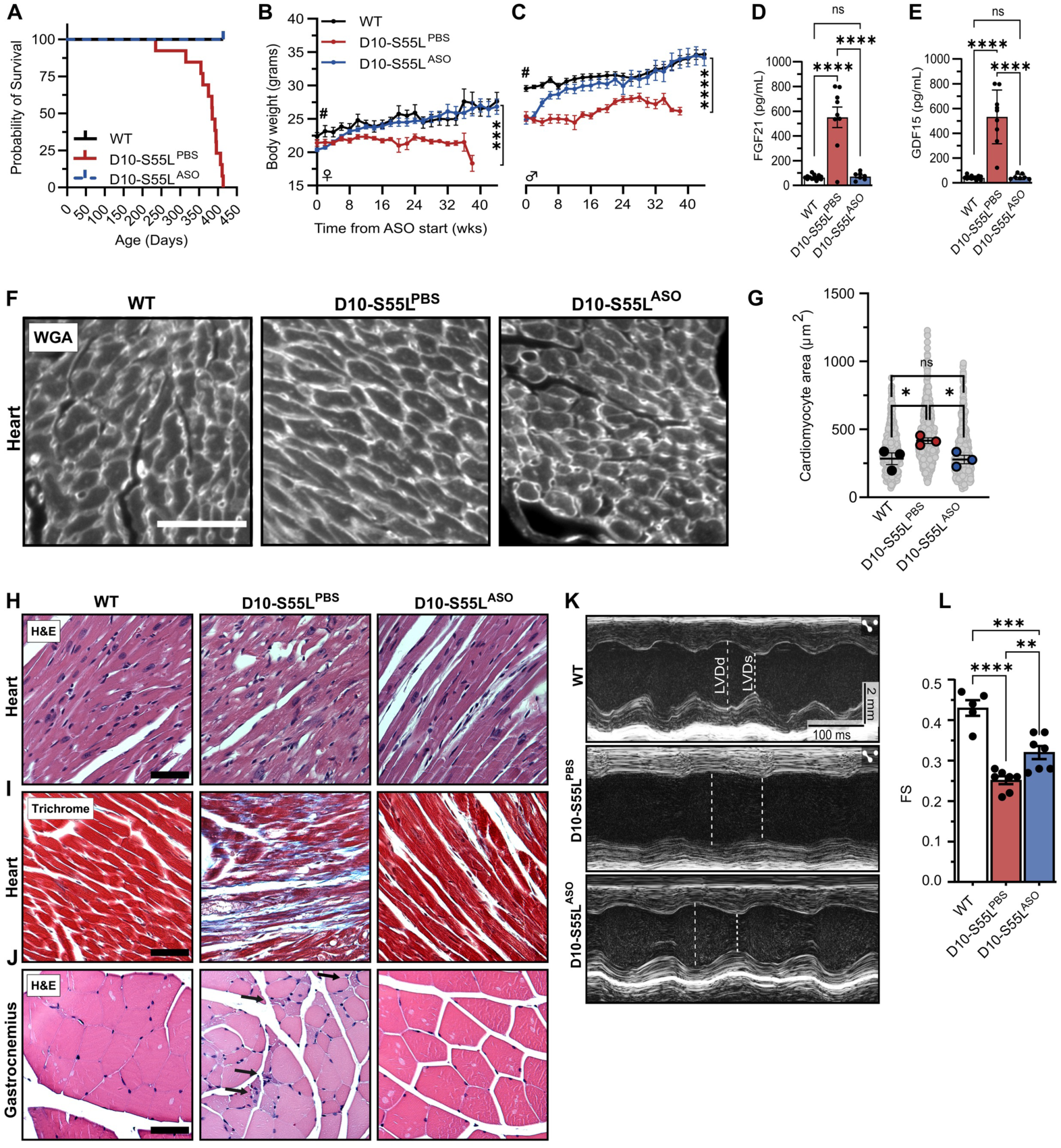
D10 ASO ameliorates disease symptoms and prevents lethality in D10-S55L mice **A)** Kaplan-Meier survival analysis. n = 13-15 per group, approximately equal numbers of males and females used. **B, C)** Body weight of female (B) and male (C) mice from beginning of treatment until end points. n = 4-9 per sex. **D, E)** Serum concentrations of FGF21 (D) and GDF15 (E) at end point. n = 7-9 per group. **F)** WGA stain of left ventricle cross sections at end point. **G)** Quantification of cardiomyocyte area. Average area per mouse in color (n = 3) and individual cells in gray. 36 cardiomyocytes/image, 6 images/mouse, 3 mice/group were assessed. **H)** H&E staining of left ventricle cross sections of heart. **I)** Masson’s trichrome stain of left ventricle cross sections of heart. **J)** H&E stain of gastrocnemius. Arrows indicate shrunken, angular fibers. For F-J, images shown are cropped fields from 40x magnification images. For all images, scale bar = 50 µm. **K,** Representative images of left ventricle (LV) serial echocardiography, showing LV internal diameter end diastole (LVDd, mm) and LV internal diameter end systole (LVDs, mm)**. L)** Fractional shortening (FS) measured in WT, D10-S55L^PBS^ and D10-S55L^ASO^ mice. n = 5-7. For **B** and **C**, initial body weight differences were compared by one-way ANOVA followed by Holm-Šídák testing, while whole body weight trajectories were compared using mixed-model ANOVA. # indicates a significant difference between WT vs. D10-S55L^ASO^ at the initial timepoint; * indicates significance for D10-S55L^PBS^ vs. D10-S55L^ASO^ body weight trajectories. For **D**, **E** and **L**, groups were compared by one-way ANOVA followed by Holm-Šídák testing. For **G**, hierarchical models were used to assess sampling independence prior to one-way ANOVA and Bonferroni testing. Data are presented as mean + SEM. *P<0.05, ****P<0.001.

We next measured the levels of two mitokines, FGF21 and GDF15, which are produced in response to mitochondrial and metabolic stress and profoundly impact whole-body metabolism and body weight by causing fat mass loss (36, 37). Serum FGF21 and GDF15 were significantly increased in D10-S55L^PBS^ mice at end point, but not in D10-S55L^ASO^ (Fig. 2D, E), indicating that body weight recovery in ASO treated mice was accompanied by decreased mitokine levels. A direct causal relationship between these observations could be investigated in the future.

Furthermore, we performed histological studies for evidence of cardiac hypertrophy and myopathy. At end point, D10-S55L^PBS^ mice displayed an increase in mean cross-sectional area of left ventricle cardiomyocytes compared to WT (416.3 ± 65.6 µm^2^ vs. 291.7 ± 49.2 µm^2^), consistent with cardiac hypertrophy, which was completely prevented in D10-S55L^ASO^ (278.3 ± 56.5 µm^2^) (Fig. 2F, G). H&E staining of the heart showed characteristic vacuolization of cardiomyocytes in D10-S55L^PBS^(^17^), which was not observed in D10-S55L^ASO^ (Fig. 2H). Trichrome staining of the heart showed accumulation of collagen in D10-S55L^PBS^, indicative of fibrosis, which was not evident in D10-S55L^ASO^ hearts (Fig. 2I). Lastly, H&E staining of gastrocnemius showed multiple angular and shrunken muscle fibers in D10-S55L^PBS^ mice, indicative of myopathy, which were not observed in D10-S55L^ASO^ (Fig. 2J).

To assess the effects of ASO on cardiac function, we treated D10-S55L mice with weekly ASO starting at 210 days of age, when the animals exhibit cardiomyopathy characterized by severe impairment of ejection fraction (23, 30). After 13 weeks of treatment, the body weight of the D10-S55L^ASO^ mice increased relative to the initial weight (Fig. S2C) indicating effective response to ASO and phenotypic improvement. At this time, we assessed heart function by M-Mode echocardiographic analysis. As expected, fractional shortening, an index of systolic function, was decreased in D10-S55L^PBS^ mice as compared to age matched WT littermates. D10-S55L^ASO^ mice showed a moderate but significant improvement (Fig. 2K, L). Similarly, left ventricular (LV) systolic diameter was significantly increased in D10-S55L^PBS^, while D10-S55L^ASO^ was not significantly different from WT (Fig. S2E). Other echocardiographic measurements (LV internal diameter end diastole, LV internal diameter end systole, interventricular septum wall, and posterior wall) were unchanged in D10-S55L^PBS^ mice relative to WT and remained unaffected by the ASO in D10-S55L^ASO^ mice (Fig. S2D, F, G).

Taken together, these results show that systemic delivery of ASO targeting *Chchd10* is remarkably effective at ameliorating disease pathology and function in heart and skeletal muscle and at preventing body weight loss and premature death in this D10 cardiomyopathy model.

### ASO treatment predominately eliminates the detergent soluble pool of D10

D10-S55L disease affected tissues accumulate high levels of D10 as well as large, detergent resistant D10 aggregates (17, 38–40). We reasoned that the therapeutic effect of D10 ASO could involve decreasing D10 accumulation and aggregation. To assess if D10 protein levels were decreased by long-term systemic ASO treatment, we first performed western blots in heart and liver from D10-WT, D10-S55L^PBS^, and D10-S55L^ASO^ mice at the respective end points. In the liver of D10-S55L^ASO^ mice, where the mutant protein does not accumulate or aggregate (17), D10 levels, normalized by the mitochondrial protein VDAC, were lowered by ∼75% and ∼57% compared to D10-WT or D10-S55L^PBS^, respectively (Fig. 3A, B). In D10-S55L^PBS^ heart, consistent with previous reports (17), we observed ∼7.0-fold D10 accumulation compared to WT, and ASO treatment mitigated this increase by ∼35%. However, the residual D10 in D10-S55L^ASO^ hearts remained ∼4.6-fold greater than in WT hearts (Fig. 3A, B). This finding suggests two possibilities, either that a modest reduction of the accumulated D10 is sufficient to produce a strong therapeutic effect or that the residual D10 consists of stable, detergent resistant proteoforms that persist upon RNA silencing, and whose pathogenic impact is less critical compared to smaller, detergent soluble forms of D10. To further investigate D10 protein aggregates, we subjected heart homogenates to detergent solubility-based fractionation prior to western blotting (Fig. S3A). We observed that D10 levels in the NP-40 soluble supernatant (S) fraction of D10-S55L^PBS^ and WT were similar, while levels in D10-S55L^ASO^ were decreased by ∼70% compared to WT and D10-S55L^PBS^ (Fig. 3C, D). Yet the NP-40 insoluble pellet (P) fraction of D10-S55L^ASO^ contained 12-fold more D10 than WT and only ∼20% less than D10-S55L^PBS^. Additionally, we performed native-PAGE comparison of the S and P fractions. We observed that D10 bands in the S fraction of D10-S55L^ASO^ were markedly reduced compared to WT and D10-S55L^PBS^ (Fig. S3B). However, high molecular weight D10 immunoreactive material that could not enter the gel was detected in the P fractions of both D10-S55L^PBS^ and D10-S55L^ASO^.

**Figure 3.**
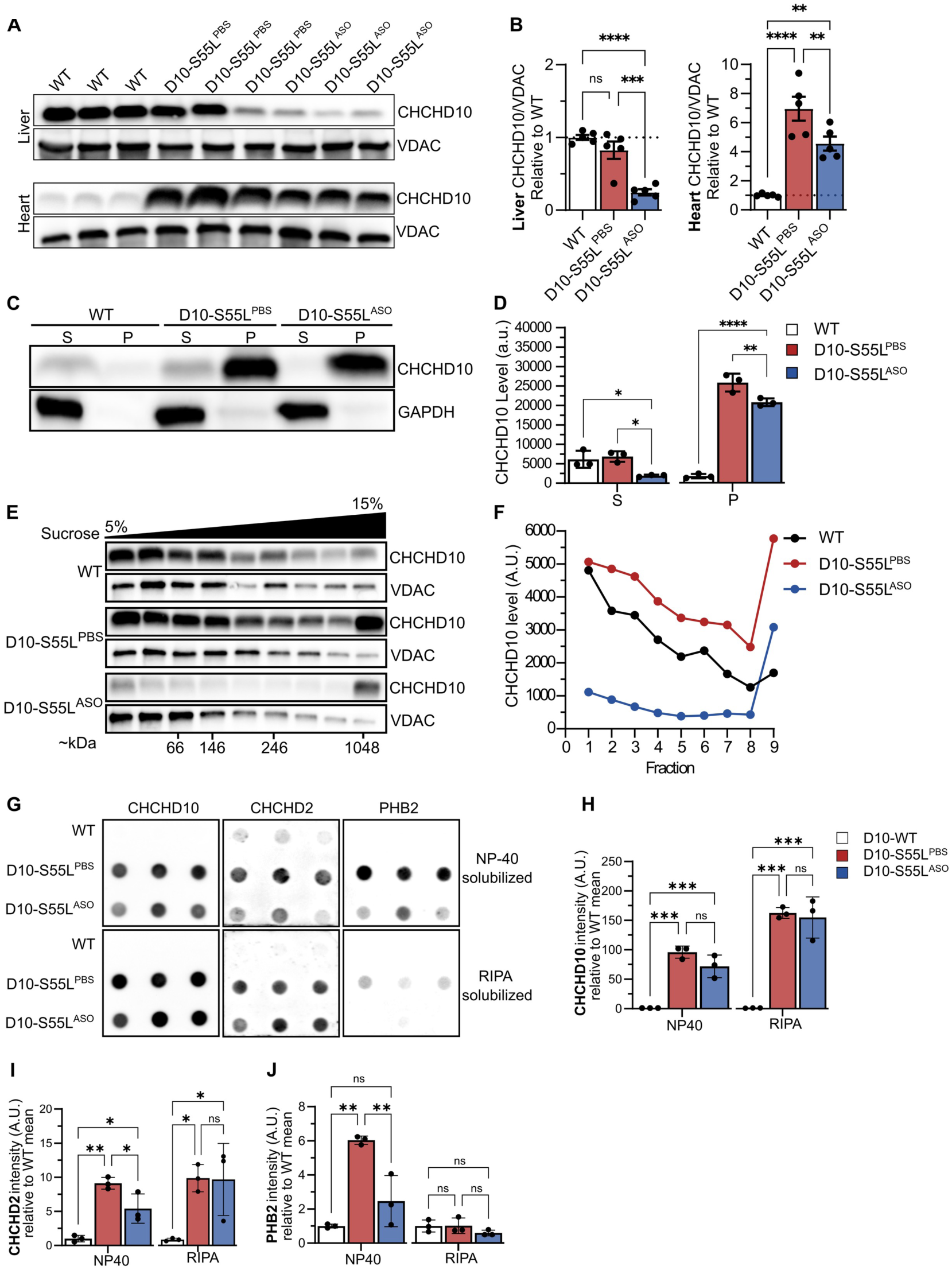
ASOs predominately decrease the soluble pool of D10 **A, B)** Representative western blots and quantification (n = 5) of D10 and loading control (VDAC) from heart and liver total tissue lysates at end point. Data in B are presented as the relative fold difference in D10 level normalized by VDAC compared to the mean of WT. **C, D)** Representative western blot and quantification (n = 3) of NP-40 soluble (S) and insoluble (P) fractions of D10, and qualitative loading control (GAPDH) from heart tissue lysates. Quantification shows D10 integrated density in arbitrary units (A.U.). **E, F)** Western blots for D10 and qualitative loading control (VDAC) after sucrose gradient ultracentrifugation of S fractions (E) and quantification (F) of D10 integrated density in each fraction. **G-J)** Filter trap assay of mouse heart homogenates at end point. Samples from 3 individual mice per group are shown, with groups organized in rows. Homogenates were solubilized prior to loading with either 1% NP-40 (top) or RIPA (bottom). Replicates of the samples were probed with antibodies for CHCHD10 (left) CHCHD2 (middle) or PHB2 (right). Quantification shows D10 integrated density in arbitrary units (A.U.) presented relative to the mean of WT (n=3). For **B**, **E,** and **H-J**, groups were compared by one-way ANOVA followed by Holm-Šídák test for pairwise comparisons. *P<0.05, **P<0.01, ***P<0.001.

To gain deeper insight into the nature of D10 proteoforms within the S fraction, we subjected it to further separation by linear sucrose gradient ultracentrifugation, which allows for crude separation of proteins and macromolecular complexes by size and mass prior to denaturation (Fig. S3C). In WT hearts, D10 was predominately found in the low molecular weight fractions (Fig. 3E, F). In D10-S55L^PBS^ hearts, D10 showed a similar separation pattern, but with an increased overall abundance and a strong peak in the highest molecular weight fraction. In D10-S55L^ASO^, D10 abundance was decreased in all fractions, with the lower molecular weight fractions showing strong suppression (77-88% reduction), and less suppression in the highest molecular weight fraction (∼46% reduction).

Additionally, we performed a cellulose acetate filter trap assay to detect large detergent-insoluble protein aggregates and probed for D10 as well as D2 and Prohibitin 2 (PHB2), which have been found to aggregate in D10 disease models (15, 17). Heart homogenates were solubilized by using RIPA or 1% NP-40, passed through the filter membrane, and then probed. In agreement with our previous findings, NP-40 and RIPA-resistant D10 aggregates were detected in D10-S55L^ASO^ at similar levels to D10-S55L^PBS^ (Fig. 3 G, H). NP-40 and RIPA-resistant D2 aggregates were also detected in D10-S55L^PBS^ and D10-S55L^ASO^, however, here we observed the NP-40 solubilized samples with a ∼40% reduction in D2 aggregates between in D10-S55L^ASO^ vs. D10-S55L^PBS^ (Fig. 3G, I). Additionally, we detected abundant NP-40 resistant PHB2 aggregates in D10-S55L^PBS^, and these aggregates were strongly reduced in D10-S55L^ASO^ (Fig. 3G, J). Intriguingly, unlike D10 and D2, the PHB2 aggregates mice were solubilized by RIPA, suggesting either a weaker interaction of PHB2 within D10/D2 aggregates or that these represent independent PHB2-containing aggregates outside of the most insoluble D10/D2 aggregates.

Taken together, these results indicate that D10 in the heart of D10-S55L mice is primarily accumulated in long-lived high molecular weight protein aggregates that are only modestly reduced by ASO. Instead, labile D10 is strongly suppressed by ASO treatment, which inhibits the synthesis of the protein. While it cannot be ruled out that a modest reduction in insoluble D10 contributes to the therapeutic effect of ASO, the findings suggest that the labile pool of low molecular weight D10 structures is the predominant driver of pathology. Analysis of co-pathological proteins, such as D2 and PHB2, further suggests that inhibiting the synthesis of new mutant D10 can alleviate disease-associated assemblies of other mitochondrial proteins.

### ASO treatment reverts disease-associated transcriptional profiles in D10-S55L mice

To gain deeper understanding of the molecular effects underpinning the therapeutic benefits of ASO we performed transcriptional profiling by bulk paired-end RNA sequencing in heart, gastrocnemius, and liver of D10-WT, D10-S55L^PBS^, and D10-S55L^ASO^ mice at end point. In heart, gastrocnemius, and liver, 14,737, 13,353, and 13,810, transcripts were identified, respectively. As expected, ASO treatment resulted in a marked decrease in D10 expression in all tissues, with residual mRNA levels of 12%, 8%, and 15% of WT levels, in heart, gastrocnemius, and liver, respectively (Fig. 4A-C). We then evaluated the overall similarity between groups across each tissue by performing principal-component analysis (PCA) on the top 500 most variable genes. PCA indicated a clear separation by genotype and treatment in heart, suggesting a prominent disease associated transcriptional profile, but not in muscle and liver (Fig. 4D-F). In agreement, hierarchical clustering on the top 50 most variable genes in heart showed a clear separation of D10-S55L^PBS^ samples from D10-S55L^ASO^ and WT samples, which clustered together (Fig. 4G). In muscle and liver, we did not observe sample clustering by genotype or treatment (Fig. 4H, I). Next, we analyzed differentially expressed genes (DEGs, padj<0.05) within each tissue using DESeq2. As expected, we observed a large number of DEGs (2,783) between D10-S55L^PBS^ and WT, in heart. D10-S55L^ASO^ vs. WT yielded only 192 DEGs, only 18 of which were shared between D10-S55L^PBS^ and D10-S55L^ASO^ (Fig. 4J). This result confirmed that D10-S55L^PBS^ have a distinct disease-related transcriptomic profile in the heart and demonstrated that ASO treatment converts the S55L gene expression profile to WT. Liver and gastrocnemius showed weaker disease-associated transcriptional changes, with 227 and 22 DEGs respectively between D10-S55L^PBS^ and WT (Fig. 4K, L). Intriguingly, ASO treatment reduced the number of DEGs in gastrocnemius (22 vs. 2) but not in liver, where DEGs were increased (227 vs. 331). Notably, only 12 liver DEGs were shared between D10-S55L^PBS^ and D10-S55L^ASO^, suggesting that in liver there are unique transcriptional changes associated with a decrease in D10, non-specific effects of ASO delivery, or both.

**Figure 4.**
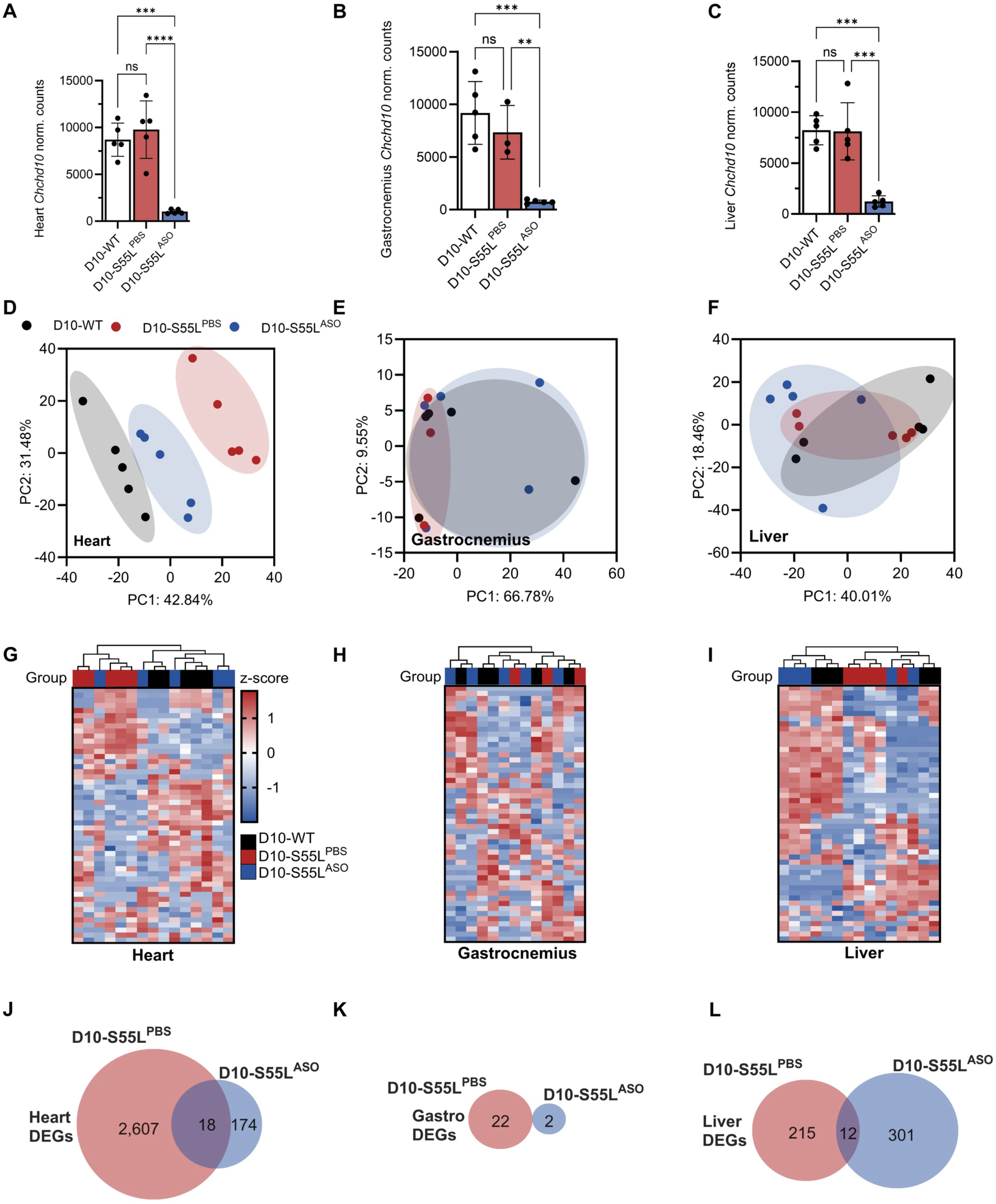
D10 ASOs revert disease associated transcriptional profiles in D10-S55L mice **A-C)** Normalized counts (counts per million reads) for *Chchd10* mRNA from heart (A), gastrocnemius (B), and liver (C), at end point. Bars show mean ± SEM, each dot represents data from one mouse, n = 3-5. Groups were compared by one-way ANOVA followed by Holm-Šídák test for pairwise comparisons. *P<0.05, **P<0.01, ***P<0.001. **D-F)** PCA of top 500 most variable genes from heart (D), gastrocnemius (E) and liver (F). **G-I)** Hierarchical clustering analyses of top 50 most variable genes from heart (G), gastrocnemius (H), and liver (I). **J-L)** Venn diagrams of differentially expressed genes (DEGs, padj<0.05) between D10-S55L^PBS^ vs. WT (Red) and D10-S55L^ASO^ vs WT (Blue). Overlapping regions indicate differential expression in both comparisons. The number of DEGs determined by DESeq2 for each comparison is shown for heart (J), gastrocnemius (K), and liver (L).

### D10 ASO correct molecular markers of cardiomyopathy, inflammation, and mitochondrial stress and restore mitochondrial function and structure in the D10-S55L heart

Previous molecular characterization of D10-S55L heart found changes indicative of cardiac hypertrophy, fibrosis, and mitochondrial stress (29, 31). To understand how disease-associated transcripts are affected by ASO treatment, we assessed the top 25 most significant DEGs with log2FC |x| > 4 found in D10-S55L^PBS^ vs. WT (Fig. 5A, Supplementary Table 1 and 4). As expected, this set included several upregulated transcripts related to cardiac inflammation, fibrosis and hypertrophic remodeling (*Ostn, Fam227b, Ptchd1, Cd207, Lgals3, Vgll2, Shisa3, Sfrp2, Vsig4, Nmrk2, Inhba, Pak3, Map1a, Map1b and Tubb3*) as well as transcripts related to mtISR, antioxidant response, and myokine production (*Mthfd2*, *Asns, Psat1, Vmn2r3, Slc7a11, Slc7a3, Gdf15, Gsta2, Uchl1, Gsta13*). The top downregulated transcripts included genes related to ion channels and cytoskeletal components, which contribute to cardiac contractility, and markers of dilated cardiomyopathy (*Scn4b, Stri1, Ano5, Tmem150c, Lgi1; Efnb3, Myot, Mhrt; Rpl3l, Chaer1, Itgb6*), as well as glucose and fatty acid metabolism (*Aldob, Acsm5*). In D10-S55L^ASO^ hearts, these transcripts were less altered (Fig. 5B, Supplementary Table 1 and 4). A similar effect of ASO was observed broadly for the top 500 most significant DEGs (D10-S55L^PBS^ vs. WT), whereby most genes in D10-S55L^ASO^ heart were less altered relative to WT (Fig. 5C). Given the prominent induction of the mtISR and mitochondrial quality control systems in D10-S55L heart, we also assessed the levels of metabolic and proteostatic markers of mitochondrial stress at the protein level, including PSAT1, MTHFD2, MTHFD1L, SHMT2, SQSTM1/p62, and LONP1. For all markers, we observed a significant increase in D10-S55L^PBS^ compared to WT, but there were no differences between D10-S55L^ASO^ and WT (Fig. 5D, E), confirming a normalization of mitochondrial homeostasis in ASO treated mice.

**Figure 5.**
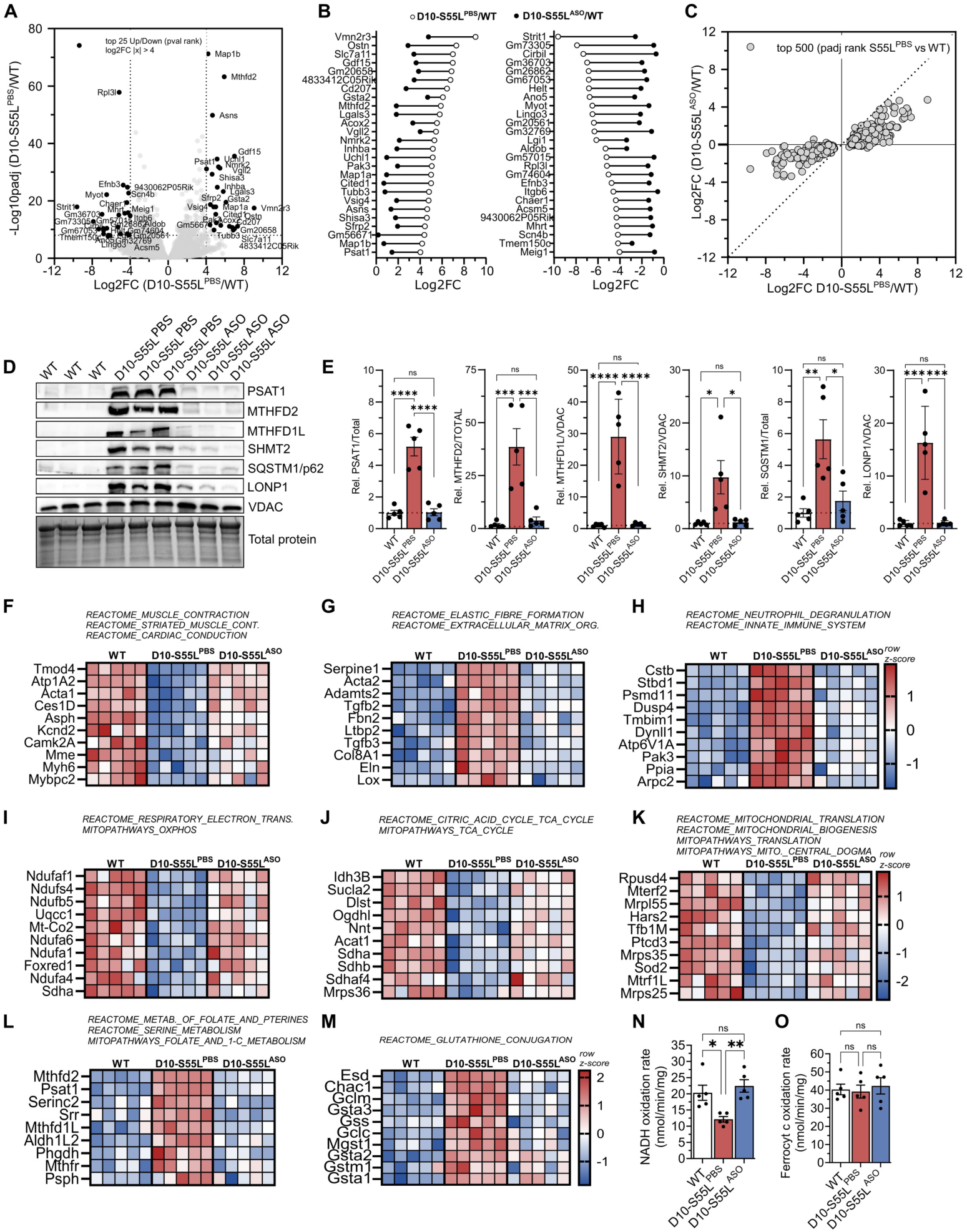
D10 ASOs correct pathological D10-S55L molecular markers in D10-S55L heart **A)** Volcano plot of D10-S55L^PBS^ vs. D10-WT heart mRNA. n = 5 per group. Most transcripts are shown as grey dots; dots corresponding to the top 25 most significantly upregulated and downregulated DEGs are labeled in black. **B)** Log2FC values of the top DEGs from panel A, ordered by foldchange for comparison between D10-S55L^PBS^ vs. D10-WT (white dots) and D10-S55L^ASO^ vs. D10-WT (black dots). Left panel shows upregulated DEGs; right panel shows downregulated DEGs. **C)** Scatterplot of RNA Log2FC between D10-S55L^PBS^ vs. D10-WT (x axis) and D10-S55L^ASO^ vs. D10-WT (y axis), for the top 500 most significant DEGs from D10-S55L^PBS^ vs. D10-WT. Dashed line with slope = 1 is shown for reference. **D)** Representative western blots for mitochondrial stress markers from endpoint heart. Depending on the marker, either total lysate or mitochondrially enriched fractions were used, and total protein stain of the membrane or the mitochondrial marker VDAC was used for normalization, as specified in the quantification shown in E. **E)** Quantification of western blots in D (n = 5). Bars represent mean ± SEM expressed relative to the mean of WT mice. **F-M)** Gene expression z-score heatmaps from heart RNAseq. Red indicates increased expression and blue indicates decreased expression relative to all samples. n = 5 per group. Each heatmap shows the top 10 most variable genes from the gene sets listed above each panel. **N)** Quantification of Complex I activity, measured as rate of rotenone-sensitive NADH oxidation from total homogenates. **O)** Quantification of Complex IV activity, measured as the KCN sensitive rate of ferrocytochrome c oxidation from total homogenates. For **N** and **O**, data are expressed as mean + SEM in units of nmol x min^−1^ x mg^−1^ protein. Dots represent individual mice (n=5). For **E**, **N**, and **O**, groups were compared by one-way ANOVA followed by Holm-Šídák test for pairwise comparisons. *P<0.05, ***P<0.01, ****P<0.001.

To validate that the molecular effects observed with ASO are indeed due to specific downregulation of D10, we tested the second D10 ASO, designed against an alternate region of exon 5 (Fig. S1) in a 4-week treatment paradigm. We confirmed that this second D10 ASO reduced D10 mRNA by approximately 50% in the heart (Fig. S4A) and significantly decreased markers of the mtISR, MTHFD1L and MTHFD2 at the protein level (Fig. S4B, C). These results demonstrate that the observed effects are specific to D10 silencing and that markers of mitochondrial stress are rapidly responsive to downregulation of D10 in the mutant heart.

To assess the effects of ASO on D10-S55L disease related biological processes more broadly, we performed GSEA on the full RNAseq dataset, using gene sets from Reactome Pathways and from MitoPathways (MitoCarta 3.0). We captured significantly enriched gene sets from D10-S55L^PBS^ vs. WT and then evaluated z-scores of variance stabilized counts for individual core enrichment genes across all three groups. We identified 22 upregulated and 21 downregulated gene sets from Reactome with FDR q-val < 0.1 (Supplementary Table 7). Using MitoPathways, one upregulated and 50 downregulated gene sets with FDR q-val < 0.1 were identified (Supplementary Table 7). Pathways related to cardiomyopathy included gene sets related to muscle contraction and cardiac conduction (Fig. 5F), extracellular matrix and elastic fibers (Fig. 5G), as well as inflammation and innate immunity (Fig. 5H). Pathways of mitochondrial function included gene sets related to oxidative phosphorylation (Fig. 5I), TCA cycle (Fig. 5J), mitochondrial protein translation and biogenesis (Fig. 5K). Furthermore, we found metabolic and antioxidant pathways linked to mtISR and oxidative stress response, such as one-carbon, serine, and glutathione metabolism (Fig. 5L, M). Overall, comparison of the expression of the top core enrichment genes across all samples showed a clear pattern of D10-S55L^ASO^ correcting towards WT (Fig. 5F-M).

Transcriptional alterations of mitochondrial pathways (Fig 5I-J) are associated with respiratory chain dysfunction in the end stage S55L heart (17, 29, 41). Because ASO treatment reversed mitochondrial stress and oxidative phosphorylation transcriptional pathway alterations, we assessed the effects of the ASO on respiratory chain complex functions. Complex I activity in the heart was decreased in D10-S55L^PBS^, and this defect was rescued in the D10-S55L^ASO^ heart (Fig. 5N). We also assessed complex IV activity, measured as the rate of oxidation of fully reduced exogenous cytochrome c, and did not detect a difference between any of the three groups (Fig. 5O).

Lastly, we assessed mitochondrial structure alterations by TEM imaging of the left ventricle wall, as mutations in D10 have been found to impair mitochondrial ultrastructure (14, 17, 42). D10-S55L mice were given ASO or PBS starting at 210 days until 310 days of age and compared with WT controls. As previously described, D10-S55L^PBS^ shows numerous mitochondria with low cristae density, vacuoles, or enveloped in multilamellar membranes, while D10-S55L^ASO^ shows intact mitochondrial morphology (Fig. S5A).

Taken together, these results suggest that ASOs ameliorate molecular, functional, and structural alterations in mitochondria and provide further evidence that downregulation of D10 in adult animals is an effective strategy to counteract D10-S55L induced pathogenesis.

### ASO treatment corrects molecular markers associated with D10-S55L in skeletal muscle and liver

Although the heart is the most severely affected organ in the D10-S55L mouse, other tissues, such as skeletal muscle, are also affected. Moreover, tissues like liver express high levels of D10, despite not showing clear pathology (17). Therefore, we studied the effects of systemic ASO on these tissues. We characterized the D10-S55L associated molecular changes in gastrocnemius. Assessment of the top 15 most significantly up and downregulated transcripts with log2FC |x| > 2 in D10-S55L^PBS^ skeletal muscle revealed upregulated transcripts indicative of mtISR activation and cellular antioxidant responses (*Mthfd2, Psat1, Cyp2e1, Asns; Depp1, Mt1, Mt2, Gsta3),* as well as pro-inflammatory markers (*Cfd, Ifi27l2a, Cd52*) and regulators of lipid metabolism *(Cdo1, Apoc1)*. Downregulated transcripts were related to glucose and NAD metabolism *(Nmrk2, Grb14)*, extracellular matrix *(Col1a2, Tnc, Fras1)*, and myogenesis *(Klhl23, Btbd8)* (Fig. 6A, Supplementary Table 2 and 5). Treatment with ASO changed the expression of these transcripts to levels similar to WT, with the exception of *Cxcl13*, a chemokine related to lymphocyte infiltration (Fig. 6B, Supplementary Table 2 and 5). Taken together, these data demonstrate that skeletal muscle shares several disease-associated molecular changes with the heart, including mtISR activation and antioxidant responses, as well as myopathy associated inflammation and remodeling of extracellular matrix. Importantly, ASO treatment attenuated these transcriptional changes in skeletal muscle. However, unlike in heart, in D10-S55L^PBS^ muscle, we did not detect significant increases in PSAT1 or MTHFD1L at the protein level (Fig. 6C). Unlike heart, LONP1 in D10-S55L^PBS^ muscle was decreased, though restored by ASO treatment. We observed that the outer mitochondrial membrane protein VDAC in total muscle lysates was reduced in D10-S55L^PBS^ samples (Fig. 6C). Furthermore, VDAC and the mtDNA binding protein TFAM were severely reduced in enriched mitochondrial fractions from these samples (Fig. S6A). Together, these results suggest either a loss of mitochondrial content or integrity in D10-S55L^PBS^ muscle. Importantly, levels of these mitochondrial proteins were restored in D10-S55L^ASO^ (Fig. 6C, Fig. S6A).

**Figure 6.**
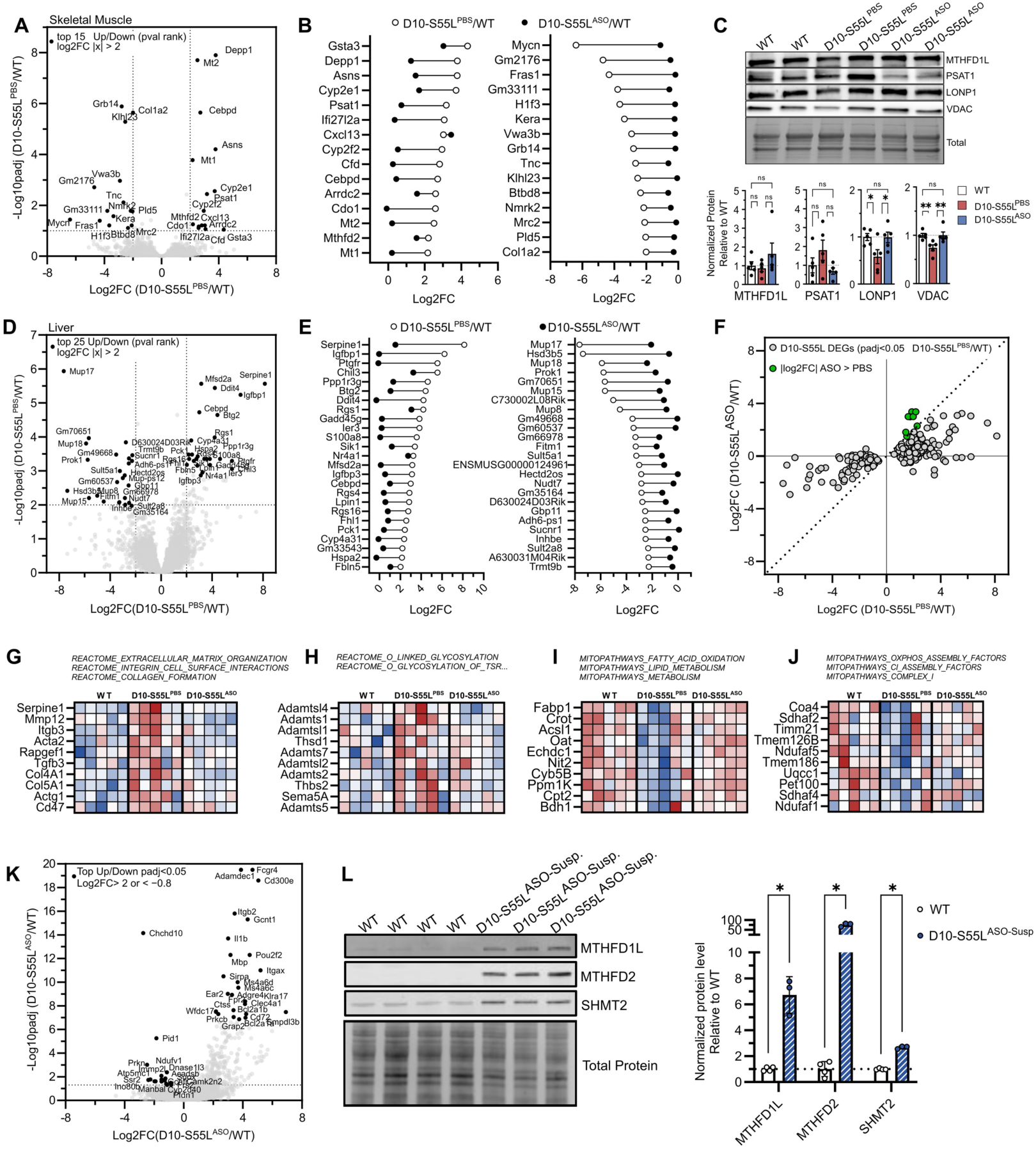
D10 ASOs correct D10-S55L molecular markers in skeletal muscle and liver **A)** Volcano plot of D10-S55L^PBS^ vs. D10-WT skeletal muscle mRNA. n = 3-5 per group. Most transcripts are shown as grey dots, while dots corresponding to the top significantly upregulated and downregulated DEGs are labeled in black. **B)** Comparison of D10-S55L^PBS^ vs. D10-WT (white dots) and D10-S55L^ASO^ vs. D10-WT (black dots) Log2FC values of the significant DEGs from panel A. Left panel, upregulated DEGs; right panel, downregulated DEGs. **C)** Representative western blot and quantification of mitochondrial proteins in skeletal muscle lysates at end point of ASO treatment. Data are presented as the fold difference in level compared to the mean of the WT, after normalization by total proteins. n = 5 per group. **D)** Volcano plot of D10-S55L^PBS^ vs. D10-WT liver mRNA. n = 5 per group. Dot colors are as in A. **E)** Log2FC values of the significant DEGs from panel D. Comparison of D10-S55L^PBS^ vs. D10-WT (white dots) and D10-S55L^ASO^ vs. D10-WT (black dots) Log2FC values of the significant DEGs from panel D. Left panel, upregulated DEGs; right panel, downregulated DEGs. **F)** Scatterplot of liver RNA Log2FC between D10-S55L^PBS^ vs. D10-WT mice (x axis) and D10-S55L^ASO^ vs. D10-WT (y axis). The values for all DEGs from D10-S55L^PBS^ vs. D10-WT mice are shown. Dashed line with slope = 1 is shown for reference. Green dots indicate genes that were not reverted by ASOs. **G-J)** Gene expression z-score heatmaps from liver RNAseq. Red indicates increased expression and blue decreased expression. n = 5 per group. Each heatmap shows the top 10 most variable genes from the gene sets listed above each panel. **K)** Volcano plot of D10-S55L^ASO^ vs. D10-WT liver mRNA. n = 5 per group. Dot colors are as in A. **L)** Volcano plot of heart mRNA from ASO-treated D10-S55L mice that were taken off ASO at 532 days and analyzed at 676 days (D10-S55L^ASO-Susp.^). Genes associated with Nrf2 and mtISR are labeled in purple and orange, respectively. n = 3 per group. **M)** Western blot (Left panel) and quantification (Right panel) of mtISR markers in the heart, 144 days after discontinuation of ASO; n = 3. For **C,** groups were compared by one-way ANOVA followed by Holm-Šídák test for pairwise comparisons. For **M,** D10-WT was compared to D10-S55L^ASO-Susp.^ by student’s t-test. For **C** and **M,** bars represent the mean ± SEM, dots represent individual mice. *P<0.05, **P<0.01, ***P<0.001.

Next, we performed a deeper investigation of the D10-S55L^PBS^ liver transcriptome which had 227 DEGs relative to WT (Fig. 6D, Supplementary Tables 3 and 6). Among the top 25 DEGs (padj rank of log2FC |x| > 2) we observed upregulated transcripts associated with liver fibrosis (*Serpine1, Ier3, Fbln5, Gadd45g, Chil3, Igfbp1, Igfbp3*) and metabolic processes, including the uptake of lipids and glucose homeostasis (*Mfsd2a, Rgs16, Lpin1; Nr4a1, Pck1, Ppp1r3g*). Unlike heart and skeletal muscle, liver did not show markers of ISR or antioxidant responses among the top DEGs; however, two of the top upregulated transcripts, *Ddit4* and *Cebpd,* are target genes of ATF4(43, 44). We only found one mtISR regulated gene, *Mthfd1l*, among the significantly upregulated transcripts. However, at the protein level we observed no changes in MTHFD1L, MTHFD2, PSAT1, and SHMT2 (Fig. S6B). Interestingly, among the top downregulated transcripts were several members of the major urinary protein gene family (*Mup17, Mup18, Mup15, Mup8, Mup-ps12*) and additional genes whose expression has been found to negatively correlate with hepatic lipid levels in disease (*Hsd3b5, Nudt7, Inhbe*) (45–49). Treatment with ASO reverted the expression changes of the top DEGs towards WT levels (Fig. 6E), with the exception of 8 transcripts which maintained a higher foldchange in D10-S55L^ASO^ compared to WT (*Il1b, Lilrb4b, Bcl2A1b, Ncf4, Ear2, C1qc, Slc1a5, Hk2)* (Fig. 6F, in green).

We then performed gene set enrichment analyses on liver RNAseq data (Supplementary Table 9). GSEA::Reactome of D10-S55L^PBS^ liver captured 43 upregulated gene sets while MitoPathways captured 13 downregulated gene sets (FDR≤0.1) relative to WT. Upregulated gene sets were related to fibrosis (extracellular matrix, collagen remodeling, cell surface interactions and PDGF signaling) as well as O-Glycosylation, although the expression of these genes was variable among individual mice (Fig. 6G, H), Downregulated mitochondrial gene sets included lipid metabolism and β-oxidation, mitochondrial protein homeostasis, as well as OXPHOS assembly factors (Fig. 6 I, J). These pathways were consistently reverted to WT levels in ASO treated mice (Fig. 6G-J). Of the mitochondrial stress markers, we observed a large increase in *Gdf15, Chac1,* and *Mthfd1l* only in two out of five D10-S55L^PBS^ samples (Fig. S6C). These results suggest that D10-S55L can affect liver mitochondrial homeostasis, although with considerable individual variability.

As noted in Fig. 4L, 301 unique DEGs were found in D10-S55L^ASO^ liver that were not found in D10-S55L^PBS^. These DEGs were mostly upregulated transcripts (283 up and 18 down), many of which were related to immune cell activation *(Fcgr4, Adamdec1, Cd300e, Pou2f2, Sirpa, Ms4a6c, Ms4a6d, Fpr2, Clec4a1, Ctss, Cd72, Grap2, Smpdl3b, Bcl2a1a)*. Downregulated transcripts included genes related to mitochondrial function and quality control (*Ndufv1*, *Atp5mc1, Immp2l, Suox, Prkn*), as well as metabolism *(Pid1, Acadsb, Gchfr*) (Fig. 6K). GSEA::Reactome identified one downregulated gene set related to insulin stimulated MAPK signaling and MitoPathways identified one upregulated gene set related to mitochondrial fatty acid metabolism (Supplementary Table 9). These data suggest that, although at 12 weeks ASO does not cause liver damage (Fig. 1), longer continuous delivery of D10 ASO induces pro-inflammatory and metabolic transcriptional changes in the liver. Whether this is specifically the result of D10 silencing or a non-specific side effect of ASO accumulation in the liver remains to be elucidated. In either case, suspension of ASO could be necessary if hepatotoxicity is suspected in the clinical setting.

To address the effect of suspending ASO in S55L mice, we tested whether the therapeutic benefits persist after suspension of ASO (D10-S55L^ASO-Susp^). A small subset of treated female mice was kept on ASO until 532 days of age and then ASO was suspended until experimental end point at 676 days. Heart D10 mRNA levels were still reduced in S55L^ASO-Susp^ compared to WT mice, but only by approximately 30% (Fig. S7A). The weight of the heart relative to tibial length of D10-S55L^ASO-Susp^ mice was unchanged relative to age-matched WT females (Fig. S7B), indicating that suspension did not cause a recurrence of hypertrophy. However, we did observe that markers of mtISR in the heart of D10-S55L^ASO-Susp^ mice were elevated at the mRNA and protein levels (Fig. 6L, M, Supplementary Tables 10 and 11). Mean GDF15 and FGF21 in serum were increased in D10-S55L^ASO-Susp^ mice, although did not reach statistical significance (Fig. S7C, D), potentially due to the small number of animals. Further, most cardiomyopathy-related DEGs which were observed in D10-S55L^PBS^ but not D10-S55L^ASO^ (Fig. 5F-H) were differentially expressed in D10-S55L^ASO-Susp^ mice (Fig. S7E). Taken together, these data suggest that suspension of ASO is associated with reactivation of mitochondrial stress and cardiomyopathic markers at the molecular level. We then sought to assess the relationship between mitochondrial stress re-activation and D10 protein levels in these mice. Intriguingly and somewhat unexpectedly, D10 heart protein levels were not significantly different between WT and D10-S55L^ASO-Susp^ (Fig. S7F), unlike D10-S55L^ASO^ mice assessed at earlier timepoints (Fig. 3A, B). Furthermore, we could not detect large-filter trappable aggregates positive for D10 from these heart samples (Fig. S7G). These preliminary findings need further validation in larger cohorts of animals of both sexes, but they at least suggest that temporary suspension of ASO could be compatible with positive clinical outcomes, as D10-S55L animals, which normally would die by 400 days, lived until they were sacrificed at 676 days. Further studies aimed at understanding how to maximize clinical benefit through careful monitoring of blood-based markers of both disease and side effects are warranted.

## Discussion

This study demonstrates that systemic ASO-mediated silencing of D10 in mice with myopathy and cardiomyopathy caused by mutant D10 leads to a remarkable disease amelioration. In symptomatic D10-S55L mice, weekly subcutaneous injections of D10 ASO substantially reduces D10 expression across multiple peripheral tissues, including liver, heart, and skeletal muscle, reverses body weight loss, and attenuates myopathy and cardiomyopathy. Importantly, this approach completely prevents early lethality in this mouse model, with all ASO treated mice surviving beyond the point of uniform lethality in PBS treated mice.

Currently, ASOs designed for reducing D10 expression in the CNS via intrathecal injections are being pursued for the treatment of ALS with mutations in D10 (NCT07095686). However, heterozygous D10 variants are associated with a spectrum of diseases impacting both the nervous system and striated muscles (6, 7) and the applicability of ASOs towards peripheral myopathic disease caused by D10 mutations had yet to be studied. Our findings suggest that reducing D10 expression throughout the periphery could be an effective therapeutic strategy for D10 mutations causing myopathy and cardiomyopathy in humans, like the p.G58R (7). Given the complex genotype-phenotype relationship in D10-linked diseases, it will be critical for future studies to identify patients who could be candidates for peripheral D10 silencing. Further, there are, indeed, translational challenges of efficient ASO delivery to the periphery, in particular, to human skeletal muscle. Although evaluating the clinical translation of the delivery platform is beyond the scope of this study, advances in transferrin receptor 1 (TfR1)-targeted delivery provide a potential path toward translation for myopathic forms of the disease. A recent study demonstrated that conjugation of ASO to a TfR1-binding Bicycle peptide enables efficient ASO delivery and target knockdown in skeletal muscle and heart in human TfR1 knock-in mice and non-human primates (50).

At the cellular level, mitochondrial perturbations are sensed and signaled by several mechanisms and lead to coordinated changes in gene transcription, protein translation, and the activity of mitochondrial quality control mechanisms, which are necessary to maintain organellar and cellular function (36, 51–55). The activation of mitochondrial stress pathways in the D10-S55L mouse model has been documented by several labs. Affected tissues show clear evidence of mitochondrial stress signaling at the RNA and protein level, such as markers of mtISR and Nrf2 activation. Mitochondrial stress responsive hormones FGF21 and GDF15 are readily detected in heart and blood of D10 mutant mice (17, 29, 31, 42, 56, 57). Furthermore, alterations in the expression of many genes regulating the metabolism of 1C units, nucleotides, amino acids, lipids, and carbohydrates are observed in this model (29, 31, 42, 57), likely as a consequence of activating mitochondrial stress pathways (55, 58–70). In this study, we utilized markers of mitochondrial stress as a readout for pathogenesis and therapeutic efficacy. We hypothesized that biallelic suppression of D10 alleviates mitochondrial stress and restores homeostasis. At the same time, we sought to confirm that peripheral silencing of D10 in adulthood does not negatively impact mitochondrial homeostasis through loss of WT protein. We show that ASO treatment suppresses mtISR markers in disease affected tissues in as little as four weeks and continues to effectively suppress them throughout the duration of the treatment. Additionally, we observe reactivation of mitochondrial stress upon suspension of ASO treatment. Therefore, our data demonstrate that removing mutant D10 in adulthood has beneficial effects on mitochondrial homeostasis.

The mitokines FGF21 and GDF15 signal mitochondrial stress systemically and allow organisms to adapt by rebalancing metabolic fluxes and modulating energy expenditure (37, 69). Blood FGF21 and GDF15 levels in ASO treated mutant mice were normalized to WT levels. Furthermore, ASO treated mutant mice made up a significant body weight difference within 8 weeks of treatment, demonstrating a rapid metabolic response to D10 silencing. We speculate that this metabolic normalization may contribute to preventing the progression of myopathy and cardiomyopathy. For example, preventing excessive lipid mobilization from white adipose tissue can alleviate toxic lipid accumulation in muscle tissues (71, 72). Intriguingly, elevated FGF21 and GDF15 in circulation is commonly observed in mitochondrial disorders but their value as pharmacodynamic biomarkers has only been demonstrated in some of these cases (73). In the case of D10-linked disease, elevated GDF15 and FGF21 were not observed in the plasma of p.R15L carriers with ALS (74), or p.G66V carriers with SMAJ (75) suggesting that these mitokines in systemic circulation may represent disease-variant specific biomarkers reflective of mitochondrial myopathy and cardiomyopathy. Importantly, our results demonstrate that blood GDF15 and FGF21 are viable biomarkers of therapeutic efficacy in this model, and future studies should determine their applicability to myopathic D10 diseases in humans.

This study contributes novel findings related to D10 protein aggregation and disease pathogenesis. The p.S55L variant and the human p.S59L equivalent have been found to aggregate both *in vitro* and *in vivo* (16–18, 31, 40, 76). In D10-S55L mouse heart tissue, D10 accumulates substantially above WT levels, is observed in large detergent-resistant aggregated forms which can be detected by filter trap assay, and also highly stable fibrillar forms detected by thioflavin staining and electron microscopy (17, 40). It has been proposed that D10 accumulation and/or aggregation in the heart plays a significant role in disease pathogenesis by burdening protein turnover systems, disrupting the IMM architecture, facilitating aberrant protein-protein interactions and co-aggregation with IMS and IMM proteins, and aberrant activation of IMM proteases (7, 14, 16–18, 31, 42). While analyzing the protein knockdown level achieved by ASO in heart tissue, we were surprised to observe that, despite strong suppression of D10 mRNA, considerable D10 protein and filter-trappable aggregates remained, even after months of silencing. These results prompted us to do further biochemical analyses of the D10 protein in samples after ∼9 months of ASO treatment, where we found that ASO strongly reduced NP-40-soluble D10 but only partially reduced NP-40-insoluble D10 aggregates and did not reduce RIPA-insoluble aggregates. Therefore, while disease progression and molecular markers of mitochondrial stress were ameliorated by ASO, as well as some co-aggregates such as D2 and PHB2, a long-lived and more detergent-resistant fraction of D10 and D2 remained. These results have several implications. First, they suggest that D10 can form long-lived aggregates that are difficult to clear but with low toxicity, as proposed for large aggregates in other proteinopathies (77–81). Second, they suggest that the more labile D10 proteoforms are the major driver of mitochondrial stress and disease progression. We speculate that mutant monomers or small oligomeric proteoforms could be more diffusible and thus have a higher propensity to form aberrant interactions within mitochondria. Further studies will be needed to address the precise mutant D10 oligomeric states *in situ*, and how these may affect D10 protein-protein and protein-membrane interactions. Of note, a pathogenic role for oligomeric proteotoxic species in mitochondria has been proposed in other neurodegenerative diseases such as Aβ oligomers causing mitochondrial dysfunction in Alzheimer’s disease (82). An alternative but non-mutually exclusive possibility is that a moderate decrease in D10 insoluble fraction could be sufficient to bring the level of D10 below the threshold of toxicity. Future studies will be targeted at characterizing the biophysical and structural properties of various mutant D10 proteoforms and separate out their intracellular interactions and consequences. Lastly, although limited in nature, our ASO suspension studies add another layer of complexity to these results. These experiments revealed that mice which had continued ASO treatment beyond the initial study endpoint and then taken off ASO for 5 months still had lower than WT heart D10 RNA levels, indicating that the silencing effect of systemic ASO is quite long-lasting. The heart of D10-S55L^ASO-Susp.^ displayed reemergence of mitochondrial stress markers, but with D10 protein levels matching WT and in the absence of unfilterable protein aggregates. These findings further support the idea that activation of mitochondrial stress does not require highly accumulated, long-lived aggregates. However, the lack of residual aggregated D10 was surprising and implies intriguing possibilities. First, that the additional time on ASO, plus any residual silencing, allows for the eventual clearance of long-lived aggregates. And second, that during the suspension phase, where new aggregates would be expected to form and accumulate, the dynamics of aggregate formation and clearance have changed compared to earlier timepoints. Additional studies will be required to gain a deeper understanding of these results.

Intriguingly, D10 is expressed in liver at levels comparable to muscle and heart, but accumulation and aggregation of D10 have not been observed (13, 17). Because the liver represents a significant site of ASO uptake (32, 83), this tissue could be affected either by strong D10 silencing or by ASO off-target effects (84, 85). For these reasons, we investigated the effects of ASO in the liver. Transcriptomic profiling revealed the induction of pro-fibrotic and pro-inflammatory programs, suggesting that, although overt liver pathology had not been described for this model previously, D10-S55L could have negative consequences for liver health. However, liver mitochondrial stress markers were distinct from heart and skeletal muscle, highlighting the tissue specificity of disease associated molecular changes. Transcriptional changes in the liver included metabolic genes related to glucose production, lipid uptake, and oxidative phosphorylation. These changes could arise from cell-autonomous perturbations in hepatocytes or could reflect the central role of liver in coordinating whole-body metabolic changes, which are driven by the more severely affected striated muscle tissues (86, 87). ASO treatment reverted disease associated changes in liver, indicating that systemic administration of ASO may provide both direct and indirect benefits to liver health. We must note that, while we did not detect blood-based liver toxicity markers in 12-week treated WT mice, we did observe transcriptional markers of liver stress in mice subjected to long-term ASO treatment mice. Although we cannot predict whether similar transcriptional changes may occur in patients, the potential impact of chronic systemically delivered D10 ASO on the liver should be considered in clinical development. Our preliminary findings showing that D10-S55L mice survive for several months after the suspension of ASO suggest that intermittent dosing, to allow for recovery from potential liver toxicity, could represent an alternative therapeutic strategy. Additionally, D10 ASO with lower liver affinity could be developed in the future.

In conclusion, our study indicates that biallelic silencing of D10 can delay or reverse pathogenic changes in an *in vivo* model of D10 disease and sheds new light on the molecular mechanisms linking D10 misfolding and aggregation to mitochondrial dysfunction and disease pathogenesis. By removing newly synthesized and labile D10 protein, ASO revert mitochondrial stress, morphological abnormalities, and respiratory chain dysfunction in D10 mutants. Our findings in the animal model suggest molecular-level therapeutic responses of ASOs against D10, which cannot readily be investigated in human patients, and thus provide additional rationale for the ongoing human clinical trial with ASO for D10 ALS [(NCT07095686), (28)]. Importantly, our findings suggest that systemic D10 ASOs could also be developed as a highly effective therapy for D10 myopathy and cardiomyopathy, including p.S59L and p.G58R D10 carriers, and argue for the development of blood mitokines as a pharmacodynamic biomarkers for D10 ASO therapy in these forms of D10-linked disease.

## Methods

### Sex as a biological variable

The CHCHD10-linked disease being modeled is not restricted to a single sex. Our study utilized both male and female mice, in equal or near-equal numbers for all analyses.

### Animals

D10-S55L mice were previously generated by a CRISPR/Cas9 approach (17) and are available from The Jackson Laboratory (Stock #028952). Breeding was set up between Chchd10^S55L/+^ heterozygous males with WT C57BL/6NJ females from The Jackson Laboratory (Stock #005304). Genotype was determined by tail DNA sequencing at Transnetyx.

### Compounds

Synthesis and purification of antisense oligonucleotides were performed as previously described (88). All oligonucleotides were 16 nucleotides in length, composed of 3 constrained ethyl (cEt)-modified ribonucleotides at each terminus flanking a central 10-deoxynucleotide DNA gap. All internucleotide linkages were phosphorothioate. ASO1 and ASO2 target the mouse *Chchd10* pre-mRNA. The sequence of ASO1 and ASO2 are 5’-TGAGAACGATCCTTCC-3’ and 5’-TAATTATGTCTCCTGT-3’, respectively.

### Blood Chemistry

Blood was collected by retroorbital draw into serum separator tubes (BD #02-675-185). Serum was separated after 30 minutes of clotting at room temperature and centrifugation at 2000 x *g* for 15 min. Serum alanine aminotransferase (ALT), albumin, creatinine (CREA), and blood urea nitrogen (BUN) were quantified on an automated clinical chemistry analyzer (AU480/Olympus AU480; Beckman Coulter).

### Survival, body weight, and food consumption measurements

The age of death or the age at which institutional guidelines required euthanasia were recorded, and probability of survival computed using Graphpad Prism (version 10.6.1) Kaplan-Meier survival analysis. Baseline body weight was measured one week prior to start of treatment at P150. After treatments began, body weight was measured biweekly. Food consumption was assessed weekly, by weighing the food in the hopper at the beginning and end of each week. Total food consumed per cage was divided by the number of mice housed per cage.

### Echocardiography

Cardiac dimensions and function were analyzed by transthoracic echocardiogram using a Vevo 3100 Imaging System (VisualSonics) as previously described (89). Briefly, mice were lightly anaesthetized with inhaled isoflurane (2% in O2). Left-ventricle M-mode was used, and all measurements were obtained from the averaged values of three consecutive cardiac cycles. Left ventricle internal diameter end diastole (LVDd) and end systole (LVDs) were measured from the M-mode traces, and fractional shortening (FS) was calculated as follows: [(LVDd—LVDs)/LVDd]. Diastolic measurements were taken at the point of maximum cavity dimension, and systolic measurements were taken at the point of minimum cavity dimension, using the leading-edge method of the American Society of Echocardiography (90).

### Serum FGF21 and GDF15 immunoassays

Blood was collected by retroorbital draw into serum separator tubes (BD #02-675-185). Serum was separated after 30 minutes of clotting at room temperature and centrifugation at 2000 x *g* for 15 min. FGF21 and GDF15 were quantified by Ella Automated Immunoassay System (Bio-techne) using the Simple Plex Cartridge Kits for mouse FGF21 and GDF15, following the manufacturer’s instructions with a sample dilution factor of 1:2.

### Quantitative PCR analysis of Chchd10 mRNA levels

Dissected tissues were snap frozen in liquid nitrogen and later processed for RNA analyses. Frozen tissue was weighed and homogenized in TRIzol (ThermoFisher #15596026), RNA was precipitated and then purified using silica membrane spin columns (Promega SV Total RNA Isolation System #Z3101 or Qiagen RNEasy #74181) with on-column DNase I digestion, before proceeding to reverse transcription of mRNA into cDNA and quantitation by qPCR. For the analysis of *Chchd10* mRNA in Fig1A-D, the following methods were used: One-step reverse transcription and real-time RT-PCR was performed with the EXPRESS One-Step SuperScript qRT-PCR kit (ThermoFisher #1178101K) using primers for *Chchd10* (FWD: CAAACAGTGCAAATACAATCACG, REV: CCTCTCCTTTCCATCAAGCTG, Probe: CTGCTCATCGCCTAACCCCTCAC), and *Gapdh* for normalization (FWD: GGCAAATTCAACGGCACAGT, REV: GGGTCTCGCTCCTGGAAGAT, Probe: AAGGCCGAGAATGGGAAGCTTGTCATC). For Fig. 1I, J the following methods were used: reverse transcription using a Reverse Transcription System (Promega #A3500) and target quantitation by qPCR using SYBR Green (ThermoFisher #4309155) on an Applied Biosystems StepOne Real-Time PCR system. *Chchd10* primers used were FWD: CACTCAGAGCGACCTAACCC; REV: GGAGCTCAGACCGTGATTGT. *Actb* was used for normalization (Qiagen #QT00095242). For all experiments, standard thermal cycling conditions and RNA input amounts were used, as recommended per manufacturer. 2–ΔΔCt method was used to compute the relative fold difference in *Chchd10* mRNA levels in experimental vs. control samples.

### Histological assessment of heart and muscle pathology

Mice were terminally anesthetized with sodium pentobarbital (150 mg/kg, i.p.) and perfused intracardially with PBS. Hearts were post-fixed in 10% neutral-buffered formalin (Sigma #HT501128) overnight at 4 °C followed by 70% ethanol before being paraffin embedded. Heart and gastrocnemius were both sectioned along the horizontal plane at 10 µm on a Vibratome (Leica). H&E staining was performed to qualitatively assess muscle fiber morphology while Masson’s Trichrome staining was used to assess fibrotic deposition of collagen (91, 92). Lastly, sections were imaged at 40x magnification on a Nikon Eclipse E600 upright polarized light microscope equipped with a QImaging 12-bit color camera.

To assess cardiomyocyte area, deparaffinized and rehydrated sections were stained with wheat germ agglutinin (WGA). Briefly, myocardial sections were stained with 40 μg/mL WGA (Invitrogen # W7024) in PBS for 30 minutes at room temperature. Widefield immunofluorescence images of WGA in the left ventricle were captured using a Leica DMIRB inverted microscope system equipped with a 20x objective (Leica N Plan L 0.40 NA), LED illumination (CoolLED pE-300 ultra), Leica I3 filter, and monochrome CCD camera (Qimaging Qclick). Cross-sectional cardiomyocyte area was analyzed using ImageJ (Fiji) software.

### Western blotting

Protein levels of D10 and other disease markers were quantified using standard western blotting methodology. Fresh or liquid nitrogen snap-frozen tissues were first rinsed in cold PBS. Prior to homogenization, heart and skeletal muscle were minced and pre-treated with 0.01% Trypsin-EDTA (Gibco # R001100) for 25 minutes before the Trypsin was inhibited using FBS (Atlanta Biologicals #S11550) and washed off by rinsing in several volumes excess PBS. Next, tissues were homogenized on ice using a glass-glass dounce homogenizer in cold isolation buffer composed of 225 mM mannitol (Sigma #63559), 75 mM sucrose (Sigma #84097), EDTA (Sigma #ED4S), and 20 mM Hepes (Sigma #54447) at pH 7.4, with freshly added protease inhibitor cocktail (ThermoFisher #78429). Tissue homogenates were centrifuged at 300 x *g* for 10 minutes to remove large debris. A portion of the supernatant was kept as total tissue homogenate and another portion was used to generate mitochondria-enriched fractions, where applicable. For mitochondria-enriched fractions, the homogenate was resuspended in a large volume (30-35 mL) of isolation buffer and centrifuged for 30 minutes at 13,500 x *g*. The supernatant was removed, the dark mitochondrial-enriched pellet was rinsed, and this centrifugation step was repeated before resuspension of the pellets in lysis buffer. Protein samples were then lysed in RIPA buffer (93) and total protein levels were quantified using the DC Protein Assay (Bio-Rad #5000111). The samples were resuspended in Laemmli sample buffer containing β-mercaptoethanol (Sigma-Aldrich #M3148), heated to 100°C and 20-40 μg protein was used per sample for gel electrophoresis. SDS-PAGE was performed using precast tris-glycine gradient gels (Bio-Rad #4569033) in buffer containing 25 mM Tris, 192 mM glycine, 0.1% SDS. Molecular weight estimation was done using colored protein standards (Bio-Rad #1610374). Gels were then transferred onto nitrocellulose (Bio-Rad # #12023945) or LF-PVDF (Bio Rad #1704150) using a Trans-blot Turbo transfer system (Bio-Rad). Total protein was labeled on the membranes using a fluorescent protein labeling reagent (Invitrogen #A44717) and imaged using a ThermoFisher iBright imaging system. After imaging, the membranes were blocked in 5% milk or BSA for 1hr at room temperature (RT) and primary antibodies were incubated overnight at 4°C. Primary antibodies used in this study include: CHCHD10 (ProteinTech #25671-AP), PSAT1 (ProteinTech #10501-1-AP), MTHFD2 (ProteinTech #12270-AP), MTHFD1L (ProteinTech #16113-1-AP), VDAC1 (Addgene #184197), LONP1 (Abcam #ab103809), GAPDH (Abcam #ab8245), SHMT2 (ProteinTech #11099-1-Ap), p62/SQSTM1 (Novus #H00008878-M01), TUBB (ThermoFisher #MA5-16308), TFAM (Santa Cruz #SC-166965). Then, membranes were incubated with the appropriate secondary HRP-conjugated antibodies (Jackson Immunoresearch #111-035-144, #115-035-146) for 1hr at RT followed by washes in TBS-T and imaged by chemiluminescence (ThermoFisher iBright). Densitometry analysis of western blot bands was performed using ImageJ (Fiji).

### Filter trap assay

Filter trap assay to detect large aggregates was performed as previously described (94). Briefly, total heart homogenates were first subjected to a low speed clearing spin (300 x *g*) and the supernatants were retained for protein quantification and solubilization in 1% NP-40 or RIPA buffer (93) for 30 minutes on ice. Cellulose acetate membranes with 0.2 µm pore size (Whatman #WHA10404126) were equilibrated with PBS-T. 200µl sample volume containing 10µg of protein were vacuumed through the membrane using a BioDot apparatus (Bio-Rad #1706545). Membranes were blocked with 5% milk for 1hr at RT and probed with anti-CHCHD10 (ProteinTech #25671-AP), CHCHD2 (Novus Biologicals #NBP3-47629), or PHB2 (Cell Signaling Technologies #14085) primary antibody overnight at 4°C. Then, membranes were incubated with secondary HRP-conjugated antibodies (Jackson Immunoresearch #115-035-146) for 1hr at RT followed by washes in TBS-T and imaged by chemiluminescence (ThermoFisher iBright). Densitometry analysis of spot intensity was performed using ImageJ (Fiji).

### Non-ionic detergent D10 fractionation

Total heart homogenates generated and resuspended in cold isolation buffer as described above were subjected to differential detergent-based fractionation. Briefly, samples were resuspended in isolation buffer to a protein concentration of 1µg/µl prior to addition of NP-40 (BioChemika #74385) to final concentration of 1% v/v. The samples were then incubated for 30 minutes on ice with periodic mixing. Then, samples were centrifuged at 16,000 x *g* for 30 minutes, resulting in soluble supernatant (S) and pellet (P) fractions. The supernatant was collected into a new tube, and both fractions were subjected to RIPA lysis and western blotting, as described above.

### Sucrose gradient protein fractionation

Samples from the NP-40 soluble fraction from the total heart tissue homogenates generated as above were subjected to further fractionation by sucrose gradient sedimentation using a published protocol (95) with minor modifications. Briefly, sucrose (Sigma-Aldrich #84097) solutions ranging from 5-15% w/v were prepared in buffer (20 mM Tris, 100 mM NaCl, pH 7.4), filtered, and then layered (1 mL each) in ultracentrifuge tubes, on ice. Samples, which were previously prepared in isolation buffer + 1% v/v NP-40, were diluted in Tris-NaCl buffer to 1 mL and layered on top of the gradient. 350 µg protein was used. The tubes were then centrifuged at 30,000 x *g* for 24h and each layer was immediately collected. Proteins were then recovered from each fraction using a standard trichloroacetic acid precipitation protocol (96). For size estimation, a column was run with NativeMark unstained protein standard (ThermoFisher #LC07525), and the SDS-gel was stained using silver-staining (Bio-Rad # 1610443) to check the size of protein peaks in each fraction.

### RNA sequencing and transcriptomic analyses

RNA was extracted from snap-frozen tissue and purified as described above. 3’RNAseq libraries were prepared from 500 ng of RNA per sample using the Lexogen QuantSeq 3’mRNA-Seq Library Prep Kit FWD for Illumina and pooled for reduced run variability. Libraries were sequenced with paired-end 86 bps on an Illumina NextSeq500 sequencer (Cornell Genomics Facility). Raw paired-end reads were processed using Trimmomatic (version 0.39) (97) to trim adapters and the BBDuk (https://bbmap.org/tools/bbduk) (version 39.27) to trim polyA and polyG tails. Trimmed paired-end reads were aligned to the mouse genome assembly GRCm39.p6 using the STAR aligner (version 2.7.0f) (98). SAM files were converted to BAM to read overlapping reads per gene using HTSeq-count (version 0.6.1) (99). Results from all samples were first subjected to quality control filtering by analyzing sequencing depth, count distribution, and PCA clustering. Two samples from skeletal muscle analyses were excluded after failing all three checks. The R package DESeq2 (version 3.21) (100) was used to obtain both normalized and variance stabilized counts and for differential expression analyses. PCA were performed on variance stabilized counts using the R package ggbiplot (version 0.6.2) and hierarchical clustering analyses were performed using the R package pheatmap (version 1.0.13). GSEA was performed using software from https://www.gsea-msigdb.org/ (101, 102). Variance stabilized counts were used as inputs and tested against mouse Reactome pathways (https://www.gsea-msigdb.org/gsea/msigdb/mouse/genesets.jsp?collection=CP:REACTOME) and MitoPathways3.0 (https://personal.broadinstitute.org/scalvo/MitoCarta3.0/human.mitopathways3.0.html). GSEA parameters used to run the analyses are available in supplementary GSEA data. We then extracted core enrichment genes from pathways with FDR ≤ 0.1 and computed per gene z-scores on count data to compare samples.

### Activity measurement of respiratory chain complexes I and IV

Activities for Complex I and Complex IV were measured spectrophotometrically using a SpectraMax M5 plate reader (Molecular Devices). Oxidation of NADH for complex I activity was assayed by absorbance at 340 nm (ε_340_nm = 6.22 mM^−1^cm^−1^). Oxidation of ferrocytochrome c for complex IV activity was assayed by absorbance at 550 nm (ε_550_ nm = 21.5 mM^−1^cm^−1^). Assays were performed on total heart homogenates first prepared in isolation buffer, as described above, subjected to one freeze thaw cycle at −80°C. For Complex I activity, a sample volume containing 10 µg protein was first diluted in buffer (20 mM HEPES, pH adjusted to 7.8 with KOH) containing 60µg/ml Alamethicin (Cayman #11425), 2 mg/ml fatty-acid free bovine serum albumin (Sigma #A6003) and 80µM Decylubiquinone (Sigma #D7911) to a final volume of 100 µL per technical replicate. Next, assay plates were loaded with 100 µL/well buffer containing 0.25 mM NADH (Sigma #N8129), 0.5 mM potassium cyanide (Sigma #60178), with or without 0.5 mM Rotenone (Sigma #557368). Samples were well mixed with the assay buffer and immediately read, every 3 s for a total of 5 minutes. For complex IV activity, a sample volume containing 2 µg protein was first diluted in buffer (50 mM Tris-HCL, pH 7.0) containing 100 mM potassium chloride (Sigma #P3911), to a final volume of 100 µL per technical replicate. Next, assay plates were loaded with 100 µL/well buffer containing 80 µM ferrocytochrome c [cytochrome C (Sigma #C2037) fully reduced using sodium bisulfite (Sigma #243973)], with or without 1M potassium cyanide. Samples were then well mixed with the assay buffer and immediately read, every 2 s for a total of 3 minutes. Quantification of rate enzymatic rates traces was performed using Python to find the trace slope, subtract rotenone or potassium cyanide-insensitive activity for Complex I and IV respectively and perform unit conversion by Beer-Lambert using the coefficients specified above. Three technical replicates per sample were averaged before sample averaging. For Complex IV samples were checked for at least 90% potassium-cyanide sensitivity.

### Heart electron microscopy

Mice were terminally anesthetized with sodium pentobarbital (150 mg/kg, i.p.) and perfused intracardially with saline followed by 4% PFA in 0.1 M phosphate buffer. Tissues were post-fixed in 4% formaldehyde, 2.5% glutaraldehyde, and 0.2% picric acid in 0.1 M sodium cacodylate buffer, pH 7.4 overnight at 4°C. 1 x 2 mm pieces of left ventricle wall were then dissected and washed several times in 0.1 M sodium cacodylate buffer. The tissue was then treated with 2% osmium tetroxide, dehydrated, and flat embedded. Ultrathin sections (70 nm) were cut, collected on copper grids, counterstained with uranyl acetate and Reynold’s lead citrate, and imaged on a transmission electron microscope (Hitachi HT7800). Images were prepared using ImageJ with minor brightness adjustments.

### Native PAGE

For Native PAGE of heart mitochondria-enriched fractions, mitochondria were resuspended to 10 µg/µL in solubilization buffer (50 mM NaCl, 50 mM Bis-Tris, 2 mM 6-aminohexanoic acid, 1mM EDTA, pH 7.0) on ice for 10 min, prior to addition of NP-40 (1% v/v final). Samples were then mixed with NativePage sample buffer (ThermoFisher #BN2003) and Coomassie G-250 dye (ThermoFisher #BN2004) to 4g/g. Electrophoresis was carried out using 4–16% bis-tris acrylamide gels (ThermoFisher #BN1002), at 4°C. After electrophoresis, the gel was transferred to a PVDF membrane, and the membrane air dried for 30 min before de-staining in methanol. Methanol was rinsed off for 1h with washes in TBS-T before proceeding to blocking and immunoblotting, as described above.

### Statistics

Statistical analyses were performed using GraphPad Prism (version 10.6.1). For comparisons among groups, statistically significant differences were assessed by one-way or two-way ANOVA. P-values were obtained for pairwise comparisons using either Fisher’s least significant difference test (where treated and untreated groups were each compared to control) or Holm-Šídák test to correct for multiple comparisons (where all means were compared with every other mean). For WGA analysis, hierarchical methods were used as described (103) to compute an intra-cluster correlation adjusted effective sample size for statistical significance testing when sampling a large number of cells from a small number of animals. Analyses were performed using R (version 4.5.1; lmerTest 3.2.0) using published scripts (103). For mouse body weight data, mixed-model analyses were used to compare body weight curves and repeat measures ANOVA to compare individual timepoints. Analyses were performed in Python (3.12.7; SciPy 1.10.0). Statistical analyses for RNAseq data were performed using DESeq2 and GSEA under default parameters.

## Supplementary figure legends

**Supplementary Figure 1. A)** Annotated transcripts and associated Ensembl IDs from the *Chchd10* gene (GRCm39:CM001003.3). The top diagram shows the most high-quality representative transcript (MANE Select) and contains 5 exons. The positions of ASO1 and ASO2 are indicated.

**Supplementary Figure 2. A)** Schematic of main D10 ASO study design. Mice received weekly subcutaneous injections of 25 mg/kg D10 ASO or PBS starting at P150. Survival was monitored for humane end points in D10-S55L^PBS^ mice. WT and D10-S55L^ASO^ mice were sacrificed at the experimental end point, when all the D10-S55L^PBS^ had reached the humane end point. Body weight (BW) was measured bi-weekly. Tissue and serum were collected at the humane or experimental end points. **B)** Average weekly food consumption per male mouse during weeks 22-40 of ASO treatment. n = 5 mice per group. **C)** Assessment of body weight change over time to indicate ASO response timing for echocardiography studies. Mice starting ASO treatment at P210 were monitored for 13 weeks and compared to WT and D10-S55L^PBS^ at which point echocardiography was performed. Data are represented as mean + SEM change in body weight from treatment start (day 0) (n=5-7). **D-G)** Additional echocardiograph parameters, including left ventricular diameter in diastole (LVDd), left ventricular diameter in systole (LVDs), interventricular septum width (IVSW), posterior wall thickness (PW). Parameters are expressed in millimeters (mm) and represented as mean + SEM. Groups were compared by one-way ANOVA followed by Holm-Šídák test for pairwise comparisons. *P<0.05.

**Supplementary Figure 3. A)** Diagram of NP-40 solubility-based fractionation technique. **B)** Immunoblotting of D10 after Blue Native-PAGE separation (20-1,200 kDa) of mitochondria solubilized with 1% NP-40. The arrows indicate bands of interest (top: D10 that failed to enter the gel; middle: high molecular weight D10-containing protein complex; bottom: low molecular weight D10 monomers and oligomers). **C)** Diagram of sucrose gradient ultracentrifugation technique.

**Supplementary Figure 4. A)** qPCR for *Chchd10* mRNA from D10-S55L striated muscle tissues after 4 weekly subcutaneous injections (50 mg/kg) of PBS or ASO2. **B)** Western blot of heart lysate from 270-300 days old D10-S55L mice treated with PBS (n=4) or ASO2 (n=5) for 4 weeks. MTHFD1L and MTHFD2 are used as markers of mtISR and beta-tubulin (TUBB) for loading control. **C)** Quantification of western blot data from panel B. For A and C, all data are presented as mean ± SEM relative to the mean of PBS-only controls. Groups were compared by two-way ANOVA followed by Holm-Šídák test for pairwise comparisons. ****P<0.001.

**Supplementary Figure 5. A)** Representative TEM images of heart left ventricle wall mitochondria from ∼P310 mice. Left column shows low magnification (direct x 1000) and right shows high magnification (direct x 10,000), with scale bars indicating 100 µm and 1 µm respectively. Boxes indicate areas which are shown in high magnification images.

**Supplementary Figure 6. A)** Representative western blot of mitochondrial markers in skeletal muscle mitochondrial fractions at end point. **B)** Representative western blot and quantification of mtISR markers in liver homogenates at end point. Markers were normalized by total protein and expressed relative to the mean of WT control (n = 5). Bars indicate mean ± SEM, dots represent independent animals. Groups were compared by one-way ANOVA followed by Holm-Šídák test for pairwise comparisons. **C)** Normalized liver RNAseq counts of selected mitochondrial stress markers at end point. Data from D10-S55L^PBS^ and D10-S55L^ASO^ are shown relative to D10-WT (dashed line). Bars indicate mean ± SEM, dots represent independent animals (n = 5).

**Supplementary Figure 7. A)** Heart *Chchd10* mRNA quantitation, extracted from RNAseq analyses presented in Figure 6L. Normalized counts are shown for WT and D10-S55L^ASO-Susp^ mice (n=3). **B)** Heart tissue weight (grams) normalized to tibia length (millimeters) from WT and D10-S55L^ASO-Susp^ mice (n=3-5). **C, D)** Serum concentrations of FGF21 (C) and GDF15 (D) at end point (n=3) from WT and D10-S55L^ASO-Susp^. **E)** Heart mRNA levels of selected cardiomyopathy-related DEGs, previously found to be altered in D10-S55L^PBS^ and rescued in D10-S55L^ASO^ (Figure 5F, G), now shown for D10-S55L^ASO-Susp^ vs WT. (n=3). **F)** Western blot and quantification of heart D10 protein for WT and D10-S55L^ASO-Susp^. **G)** Filter trap of heart lysates subjected to NP-40 or RIPA solubilization. Filter trap of heart lysates subjected to NP-40 or RIPA solubilization. Replicates of the samples were probed with anti CHCHD10 antibodies

## Supplementary tables

**Supplemental Table 1**. RNAseq Heart normalized and variance stabilized counts

**Supplemental Table 2**. RNAseq Skm normalized and variance stabilized counts

**Supplemental Table 3**. RNAseq Liver normalized and variance stabilized counts

**Supplemental Table 4**. RNAseq Heart differential expression analyses (D10-S55L^PBS^ vs. WT; D10-S55L^ASO^ vs. WT; D10-S55L^ASO^ vs. D10-S55L^PBS^)

**Supplemental Table 5**. RNASeq Skm differential expression analyses (D10-S55L^PBS^ vs. WT; D10-S55L^ASO^ vs. WT; D10S-55L^ASO^ vs. D10-S55L^PBS^)

**Supplemental Table 6**. RNAseq Liver differential expression analyses (D10-S55L^PBS^ vs. WT; D10-S55l^ASO^ vs. WT; D10-S55L^ASO^ vs. D10-S55L^PBS^)

**Supplemental Table 7**. RNAseq Heart GSEA (Reactome and MitoPathways NES>0; NES<0)

**Supplemental Table 8**. RNAseq Skm GSEA (Reactome and MitoPathways NES>0; NES<0)

**Supplemental Table 9**. RNAseq Liver GSEA (Reactome and MitoPathways NES>0; NES<0)

**Supplemental Table 10**. RNAseq Heart ASO Susp normalized and variance stabilized counts

**Supplemental Table 11**. RNAseq Heart ASO Susp differential expression analyses (D10-S55L^ASO-Susp^ vs. WT)

**Supplemental Table 12**. RNAseq Heart D10-S55L^ASOSusp^ GSEA (Reactome and MitoPathways NES>0; NES<0)

## Study approval

All animal procedures were conducted under animal protocols approved by and in accordance with Weill Cornell Medicine (WCM) Animal Care and Use Committee or the Institutional Animal Care and Use Committee of Ionis Pharmaceuticals. All animal procedures were performed according to the Guidelines for the Care and Use of Laboratory Animals of the National Institutes of Health.

## Data availability

Source data for each figure can be found in the supplemental material. Raw transcriptomics data has been deposited to NCBI Sequence Read Archive, accession PRJNA1469575.

## Author Contributions

Conceptualization and design: K.M., P.J., K.L., G.M., H.K. Key reagent contribution: P.J., K.L. Sample preparation, data acquisition and analysis: K.M., N.M.S., K.L., N.S., I.L., J.D. D.Z., O.M., H.K. Interpretation of results and critical feedback: K.M., P.J., N.M.S., K.L., D.E., A.D., G.M., H.K. Manuscript writing: K.M., N.M.S., P.J., K.L., G.M., H.K.

## Acknowledgements

We would like to thank the Cornell Institute of Biotechnology Genomic Facility for sequencing services, the Weill Cornell Medicine Pathology Core Laboratory for histology services. Some figure panels were created with the help of BioRender.com.

