## Supplemental Figures for "Silencing Chchd10 with antisense oligonucleotides ameliorates disease in a CHCHD10-S55L mouse model of mitochondrial cardiomyopathy"

Figure S1

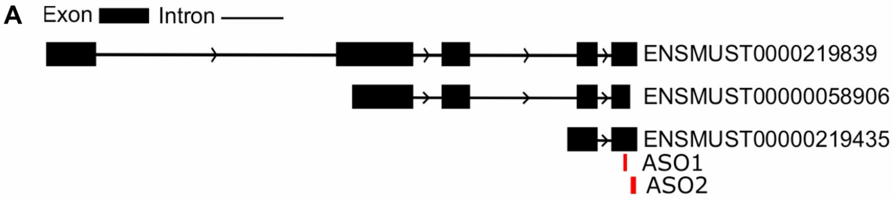


**Supplementary Figure 1. A)** Annotated transcripts and associated Ensembl IDs from the *Chchd10* gene (GRCm39:CM001003.3). The top diagram shows the most high-quality representative transcript (MANE Select) and contains 5 exons. The positions of ASO1 and ASO2 are indicated.

Figure S2

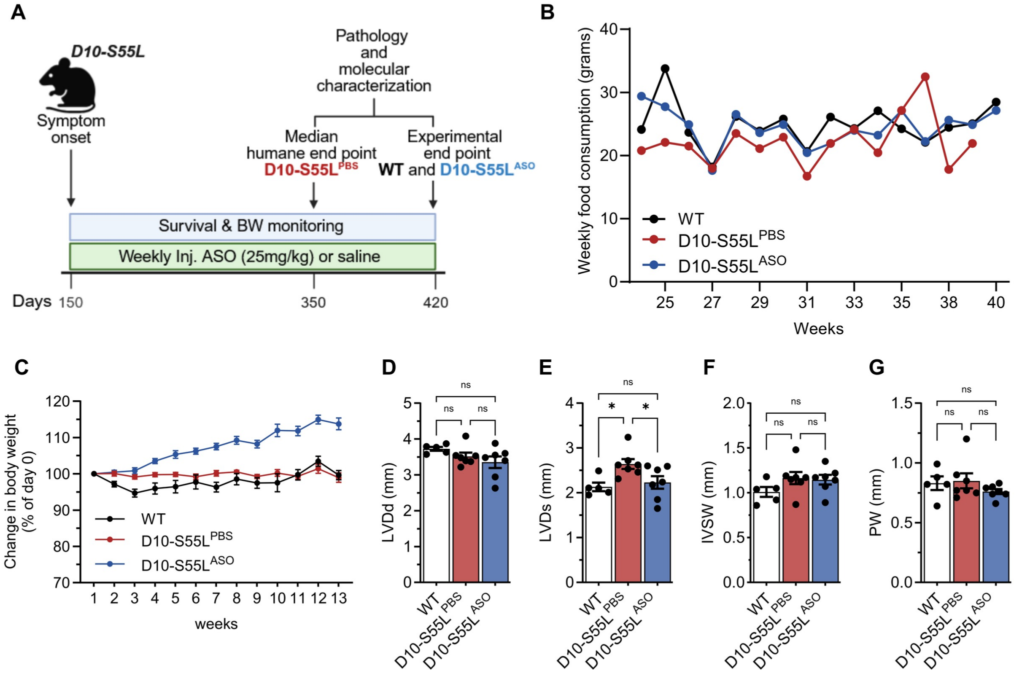



**Supplementary Figure 2. A)** Schematic of main D10 ASO study design. Mice received weekly subcutaneous injections of 25 mg/kg D10 ASO or PBS starting at P150. Survival was monitored for humane end points in D10-S55L$^{PBS}$ mice. WT and D10-S55L$^{ASO}$ mice were sacrificed at the experimental end point, when all the D10-S55L$^{PBS}$ had reached the humane end point. Body weight (BW) was measured bi-weekly. Tissue and serum were collected at the humane or experimental end points. **B)** Average weekly food consumption per male mouse during weeks 22-40 of ASO treatment. n = 5 mice per group. **C)** Assessment of body weight change over time to indicate ASO response timing for echocardiography studies. Mice starting ASO treatment at P210 were monitored for 13 weeks and compared to WT and D10-S55L$^{PBS}$ at which point echocardiography was performed. Data are represented as mean + SEM change in body weight from treatment start (day 0) (n=5-7). **D-G)** Additional echocardiograph parameters, including left ventricular diameter in diastole (LVDd), left ventricular diameter in systole (LVDs), interventricular septum width (IVSW), posterior wall thickness (PW). Parameters are expressed in millimeters (mm) and represented as mean + SEM. Groups were compared by one-way ANOVA followed by Holm-Šídák test for pairwise comparisons. *$P<0.05$.

Figure S3

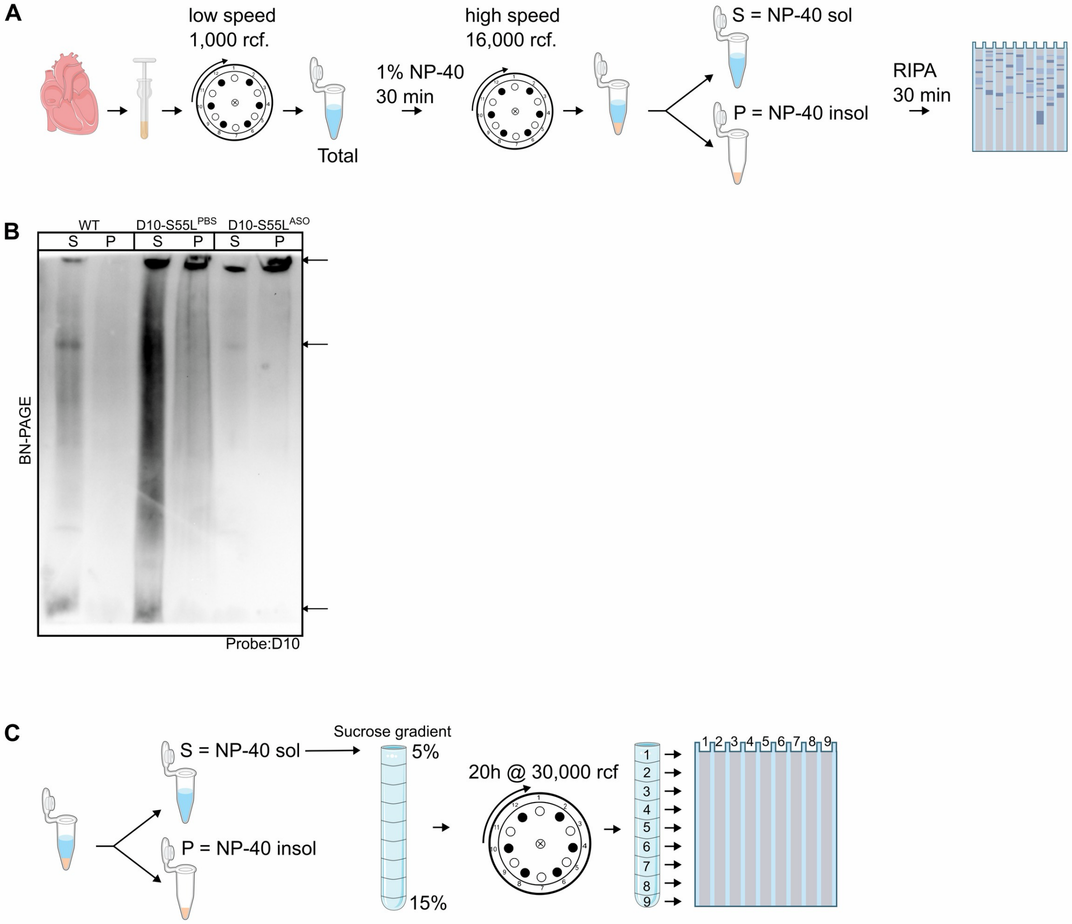



**Supplementary Figure 3**. **A)** Diagram of NP-40 solubility-based fractionation technique. **B)** Immunoblotting of D10 after Blue Native-PAGE separation (20-1,200 kDa) of mitochondria solubilized with 1% NP-40. The arrows indicate bands of interest (top: D10 that failed to enter the gel; middle: high molecular weight D10-containing protein complex; bottom: low molecular weight D10 monomers and oligomers). **C)** Diagram of sucrose gradient ultracentrifugation technique.

Figure S4

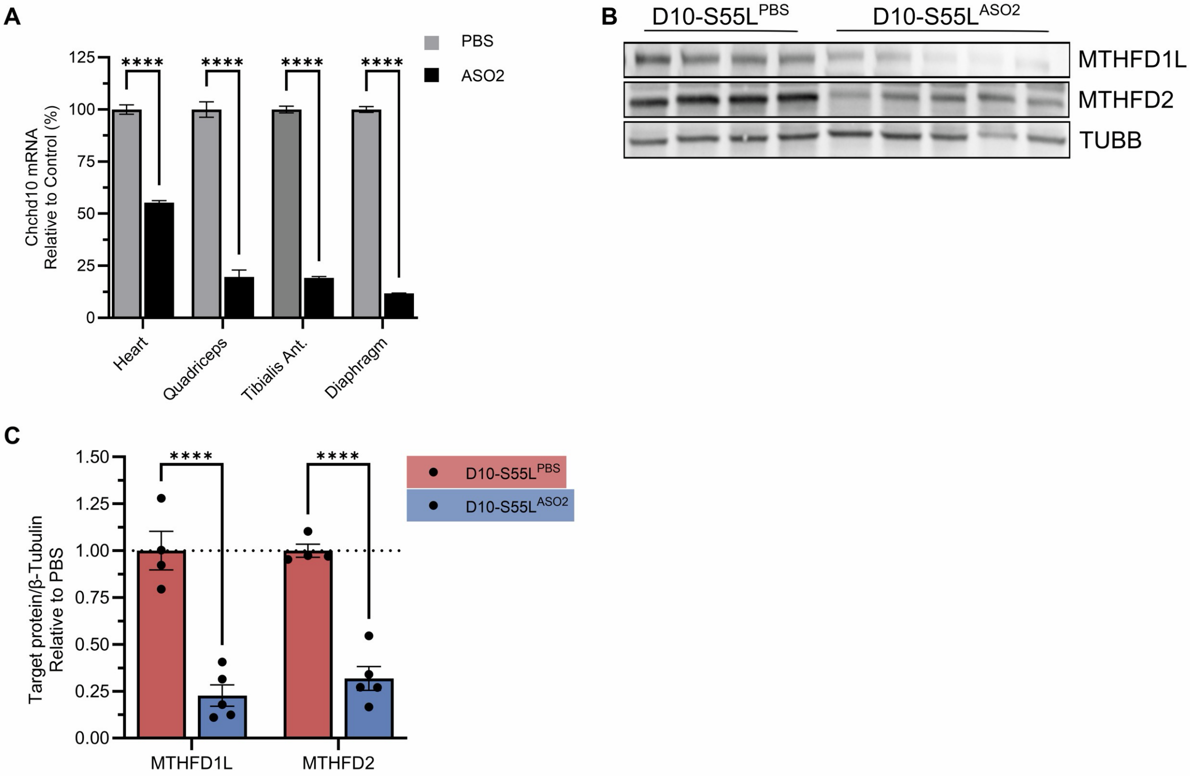


**Supplementary Figure 4. A)** qPCR for *Chchd10* mRNA from D10-S55L striated muscle tissues after 4 weekly subcutaneous injections (50 mg/kg) of PBS or ASO2. **B)** Western blot of heart lysate from 270-300 days old D10-S55L mice treated with PBS (n=4) or ASO2 (n=5) for 4 weeks. MTHFD1L and MTHFD2 are used as markers of mtISR and beta-tubulin (TUBB) for loading control. **C)** Quantification of western blot data from panel B. For A and C, all data are presented as mean ± SEM relative to the mean of PBS-only controls. Groups were compared by two-way ANOVA followed by Holm-Šídák test for pairwise comparisons. ****$P<0.001$.

Figure S5

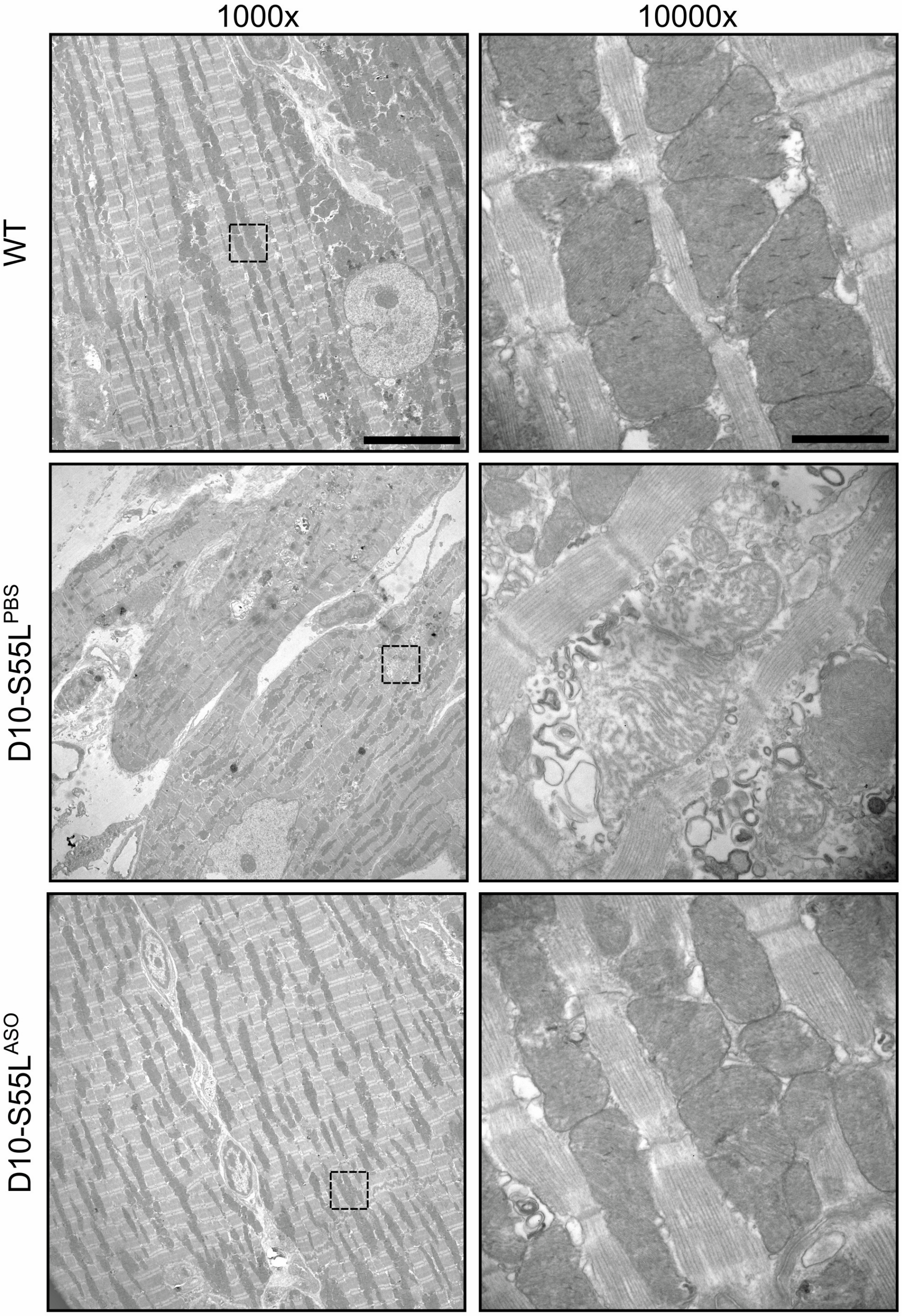


**Supplementary Figure 5. A)** Representative TEM images of heart left ventricle wall mitochondria from ~P310 mice. Left column shows low magnification (direct x 1000) and right shows high magnification (direct x 10,000), with scale bars indicating 100 μm and 1 μm respectively. Boxes indicate areas which are shown in high magnification images.

Figure S6

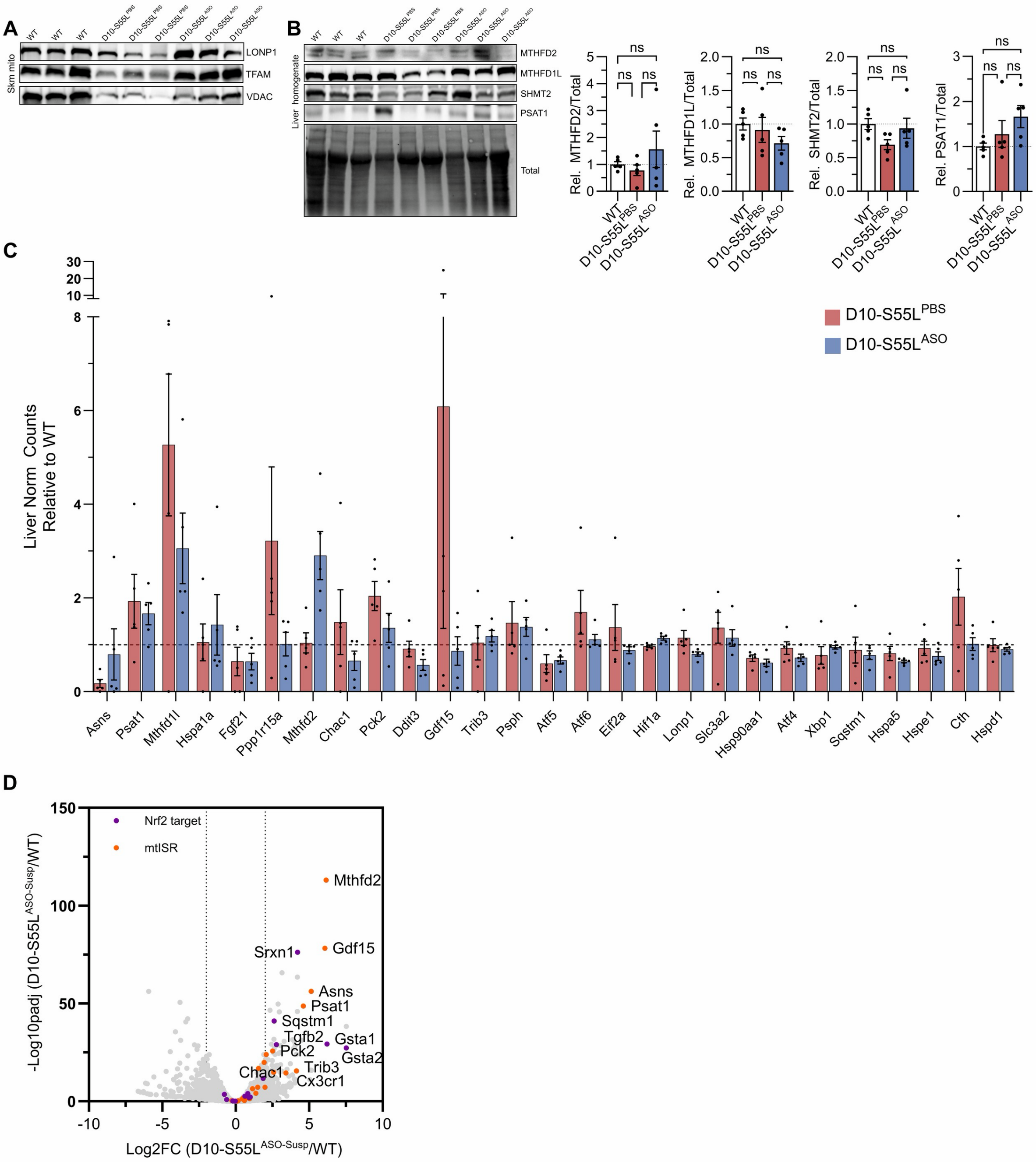



**Supplementary Figure 6. A)** Representative western blot of mitochondrial markers in skeletal muscle mitochondrial fractions at end point. **B)** Representative western blot and quantification of mtISR markers in liver homogenates at end point. Markers were normalized by total protein and expressed relative to the mean of WT control (n = 5). Bars indicate mean ± SEM, dots represent independent animals. Groups were compared by one-way ANOVA followed by Holm-Šídák test for pairwise comparisons. **C)** Normalized liver RNAseq counts of selected mitochondrial stress markers at end point. Data from D10-S55L$^{PBS}$ and D10-S55L$^{ASO}$ are shown relative to D10-WT (dashed line). Bars indicate mean ± SEM, dots represent independent animals (n = 5).

Figure S7

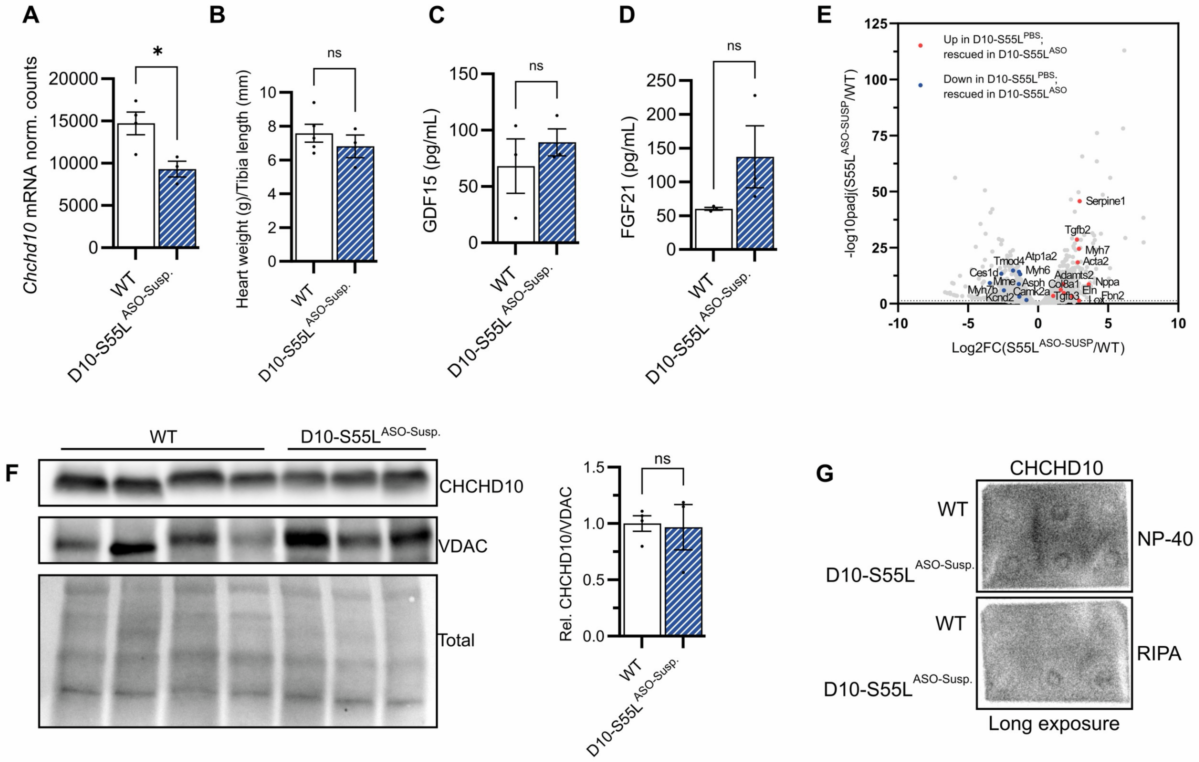



**Supplementary Figure 7. A)** Heart *Chchd10* mRNA quantitation, extracted from RNAseq analyses presented in Figure 6L. Normalized counts are shown for WT and D10-S55L$^{ASO-Susp}$ mice (n=3). **B)** Heart tissue weight (grams) normalized to tibia length (millimeters) from WT and D10-S55L$^{ASO-Susp}$ mice (n=3-5). **C, D)** Serum concentrations of FGF21 (C) and GDF15 (D) at end point (n=3) from WT and D10-S55L$^{ASO-Susp}$. **E)** Heart mRNA levels of selected cardiomyopathy-related DEGs, previously found to be altered in D10-S55L$^{PBS}$ and rescued in D10-S55L$^{ASO}$ (Figure 5F, G), now shown for D10-S55L$^{ASO-Susp}$ vs WT. (n=3). **F)** Western blot and quantification of heart D10 protein for WT and D10-S55L$^{ASO-Susp}$. **G)** Filter trap of heart lysate subjected to NP-40 or RIPA solubilization. Replicates of the samples were probed with anti-CHCHD10 antibody.
